# ddigitize: An Interactive Web-Based Tool for Extracting Data from Scientific Plots

**DOI:** 10.64898/2026.12.27.776952

**Authors:** Robert Lindroos, Jeanette Hellgren Kotaleski

## Abstract

A substantial volume of scientific data exists only in graphical form within published literature, making quantitative reanalysis challenging. Although there are several digitization tools, they are primarily designed to extract discrete summary statistics from bar, box, or scatter plots. For continuous biological traces such as electrophysiology recordings, dose-response curves, and kinetic data, most existing tools return discrete points or piecewise-linear approximations that require dense point placement, and the few that offer smooth interpolation provide neither direct control over the curve nor automatic fitting to the image. We developed **ddigitize**, an open-source, browser-based tool that introduces a mathematically principled approach to digitization by representing curves as smooth cubic Bézier chains. Users place a few anchor points along a trace, and the tool fits a smooth, kink-free Bézier curve through them. The fit can then be manually fine-tuned using intuitive handles. Based on user-defined axes, the software translates image pixels into data coordinates. Additional features include multi-path support, full undo/redo functionality, and the preservation of manual adjustments during editing. **ddigitize** successfully extracts data from diverse plot types including dose-response curves, multi-curve electrophysiology recordings (action potentials, local field potentials, Ca^2+^ imaging), and pharmacokinetic traces. On synthetic figures with known generating functions, traces with adjusted handles had a mean error of at most 0.3% of the *y*-axis range. The tool requires no installation and runs entirely in the browser. Data are exported in JSON and CSV formats compatible with common analysis software. Evaluation of LineFormer, a state-of-the-art automated line chart parser, showed that detection was reliable at two curves but failed in some conditions already at four curves. Above four curves, detection errors occurred in most combinations of visual style and curve overlap; figures in which the curves crossed one another produced the most over-detection, and where curves overlapped, the detected traces frequently switched between neighboring curves. **ddigitize**’s human-in-the-loop workflow avoids these failure modes by establishing curve identity explicitly through user-placed anchor points. The combination of manual control and automated fitting makes it particularly suitable for complex biological traces where existing automated methods often remain unreliable.

## Introduction

Quantitative reanalysis of published studies often requires recovering numerical data from figures, since raw datasets are frequently unavailable, particularly for older studies and in disciplines where data-sharing practices remain inconsistent. Although several digitization tools exist, they are primarily designed to extract discrete data points or summary statistics from bar charts, scatter plots, box plots, and histograms. For continuous biological traces—such as electrophysiological recordings, dose–response relationships, and kinetic measurements—these tools typically rely on dense manual point placement and piecewise-linear interpolation, providing no smooth mathematical representation of the underlying curve.

In contrast, modern computer graphics and geometric design rely heavily on parametric curve representations, most notably Bézier curves. Developed independently by Paul de Casteljau and Pierre Bézier in the late 1950s and early 1960s [1, 2], Bézier curves represent smooth paths using a small number of control points combined through Bernstein polynomial blending functions [3]. Their intuitive geometry, local controllability, and smoothness made them foundational to early computer-aided geometric design (CAGD) [4], and they remain the standard representation for freeform curves in vector graphics and digital typography.

The related problem of fitting smooth parametric curves to digitized point sets has a long history in computer graphics. In particular, Schneider developed a widely cited algorithm for approximating digitized curves with piecewise cubic Bézier segments using least-squares optimization and geometric (*G*^1^) continuity constraints [5]. Despite this rich literature, Bézier-based representations have seen little adoption in scientific plot digitization software. Furthermore, classical curve-fitting approaches generally assume that a suitable set of digitized points is already available. In contrast, **ddigitize** addresses the broader problem of extracting, fitting, editing, and calibrating curves directly from scientific plots through an interactive user-guided workflow.

## Existing Digitization Tools and Their Limitations

Several software packages are available for plot digitization. Pick et al. [6] provide a comprehensive comparison of several tools, including GraphClick, DataThief, WebPlotDigitizer, metagear, digitize, and their own package, metaDigitise. Their review emphasizes workflow and metadata-management capabilities, including experimental metadata capture, grouped analyses, and batch processing of multiple figures.

From the perspective of continuous curve extraction, however, important limitations remain. **metaDigitise** focuses on recovering descriptive statistics from bar charts, box plots, scatter plots, and histograms, and does not directly support line-trace extraction [6]. **WebPlotDigitizer** [7, 8] includes an automated line-following algorithm that traces pixel intensities; **PlotDigitizer** [9] offers similar autotracing capabilities in its paid Pro version. In both cases the output remains a collection of discrete points without an underlying smooth curve model. Older desktop tools such as DataThief [10] similarly represent extracted data as point sequences connected by straight-line segments. Engauge Digitizer [11] is an exception: it can connect the digitized points with an interpolating cubic spline, but the spline cannot be edited directly and is not fitted to the image.

Recent advances in computer vision and deep learning have enabled increasingly automated approaches to scientific figure analysis, including chart understanding, keypoint-based data extraction, instance segmentation, and semantic segmentation for line-chart parsing [12–15]. These methods have demonstrated impressive performance on standardized benchmark datasets and substantially reduce the manual effort required to recover data from scientific figures. However, their performance generally depends on the availability of representative annotated training data and may degrade when applied to heterogeneous scientific figures containing densely packed or overlapping traces, embedded subfigures, rasterization artifacts, handwritten annotations, or ambiguous axis structures. Such figures often require continuity-based interpretation to distinguish visually similar curves that share common regions or overlap extensively. Furthermore, existing automated approaches typically reconstruct curves as discrete sampled coordinates or pixel-level segmentations rather than compact, editable mathematical representations that can be interactively refined or exported for exact reconstruction.

**ddigitize** adopts a complementary human-in-the-loop strategy, replacing piecewise-linear digitization with smooth, editable mathematical curves. Users place a sparse set of anchor points along a trace; the software constructs a smooth Bézier representation that is automatically refined to align with the underlying image and remains fully editable through intuitive control handles. Multiple labeled traces can be extracted simultaneously. Because the application runs entirely within a web browser, no installation is required; the application is available at https://mbgm-lab.github.io/ddigitize/. The complete source code is freely available under an open-source license.

## Methods

### Software Architecture

**ddigitize** is implemented as a fully client-side web application: all computation runs in the browser using the HTML5 Canvas API for rendering and vanilla JavaScript (no framework dependencies) for all processing logic, with no server-side component required. The Bézier chain generation, image fitting, parametric optimization, coordinate calibration, and data export are all implemented natively in JavaScript with no external dependencies; the application can be served from any static file host with no backend required. The architecture covers image handling (upload, display, zoom, pan), point management, Bézier curve generation, image fitting, coordinate transformation, and data export. All data remain in the local browser session; once loaded, the tool operates entirely offline.

### User Workflow

The typical workflow follows these steps (Fig 1):

**Fig 1.**
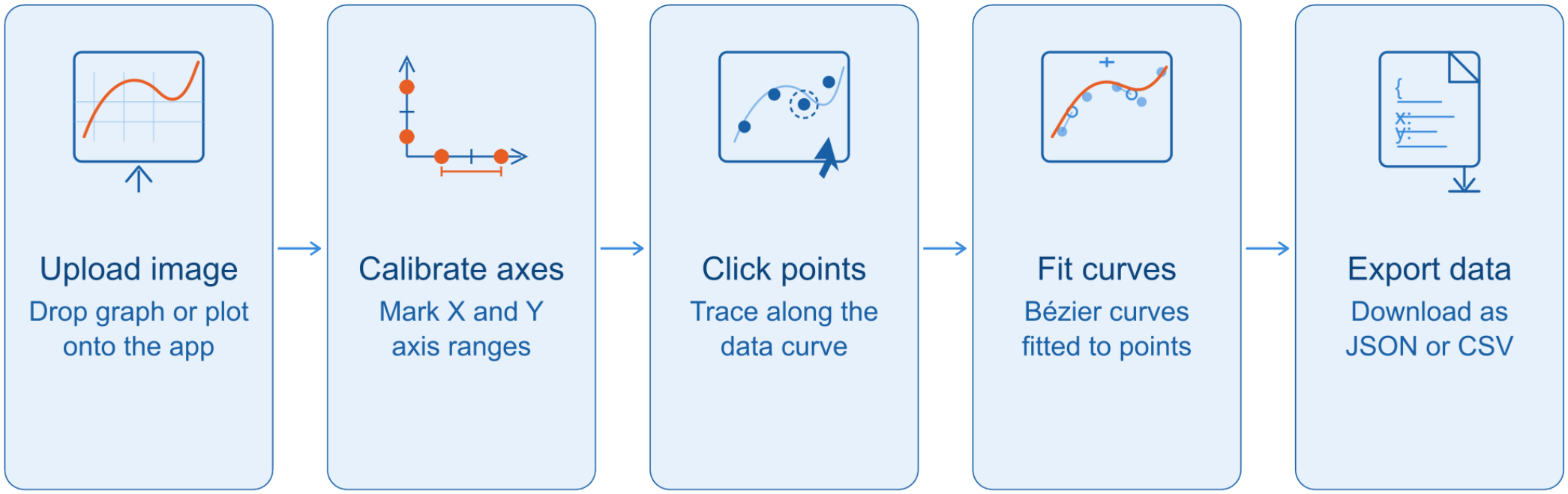
Overview of the ddigitize workflow. Steps proceed left to right: upload a plot image, define the coordinate system by marking reference points on each axis, place anchor points along the curve of interest, generate a smooth Bézier curve fit with optional automatic image-snapping, and export the digitized data as JSON or CSV.

1. **Image upload**: User loads a graph image (PNG, JPG, or other formats) via file picker, drag-and-drop, or clipboard paste (Ctrl+V)
2. **Coordinate calibration** (optional): User defines X and Y axes by clicking known reference points and entering their data-coordinate values; the interface automatically prompts for each axis in sequence
3. **Point placement**: User clicks to place anchor points along the curve of interest; live coordinate readout assists accurate placement; a precision cursor mode (toggled with `f`) and arrow-key nudging enable sub-pixel positioning
4. **Curve generation**: User selects either straight lines or smooth Bézier curves to constrain the fit
5. **Automatic fitting**: For smooth curves, the algorithm fits the curve to the trace in the image
6. **Manual refinement**: User drags control points to fine-tune curve shape; Ctrl+Shift+drag translates the entire path; holding Shift during a drag reduces movement to one-fifth speed for fine adjustment; a Tab key cycles the selection ring through overlapping control points; zoom (scroll wheel) and pan (right-click drag) enable precise navigation
7. **Multi-curve extraction**: User creates additional named paths for other curves in the image
8. **Data export**: User downloads extracted data as JSON or CSV
9. **Session resumption** (optional): A previously exported JSON file can be loaded via the “Load session” button to restore all calibration settings and traced curves; the user can then continue editing or add further traces

A complete description of all interface features and keyboard shortcuts is provided in the manual (S1 File). A step-by-step video demonstration of a typical digitization workflow is available as S1 Video.

### Curve Representation Overview

Smooth curves are represented as chains of cubic Bézier segments connecting consecutive user-placed anchor points. The user places anchors at visually meaningful positions (peaks, troughs, inflection points), and the software constructs a smooth curve through all of them. Because only anchor positions are known, tangent directions must be estimated from neighboring anchor positions rather than from the true local slope of the underlying trace. This approximation works well when anchors are placed at roughly uniform intervals along a smoothly varying curve, but can be imprecise if anchors are sparse or unevenly spaced. Two refinement layers compensate: automatic image fitting adjusts the curve toward the actual pixel trace, and the user can drag control handles to correct any remaining discrepancy. The full construction and fitting process is illustrated in Fig 2.

**Fig 2.**
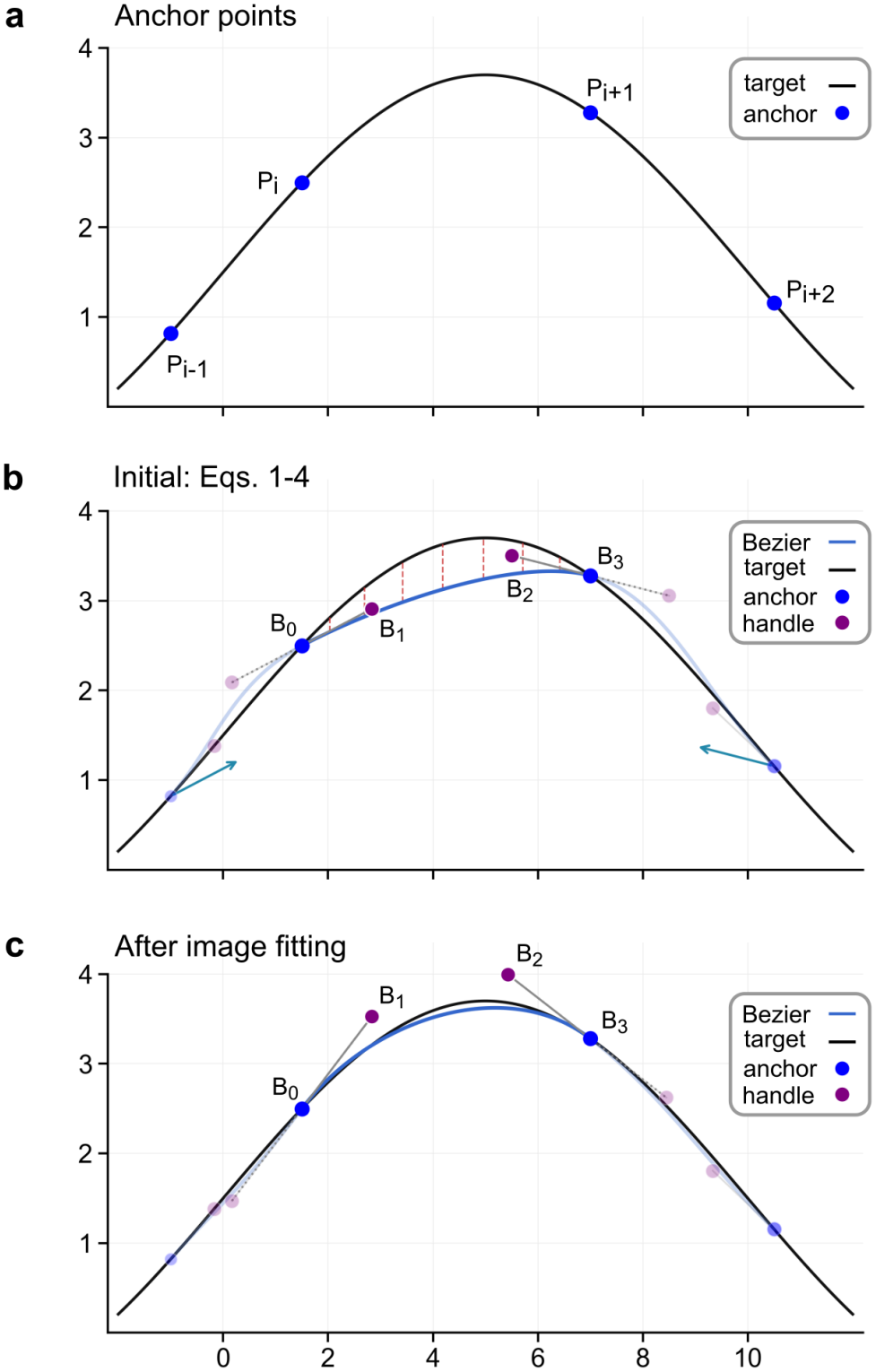
Cubic Bézier segment: initial placement and image fitting. **(a)** Target trace (black) with user-placed anchor points *P*_*i−*1_, *P*_*i*_, *P*_*i*+1_, *P*_*i*+2_ (blue filled circles). **(b)** Initial control point placement from Eqs (1)–(4): anchors *B*_0_ (= *P*_*i*_) and *B*_3_ (= *P*_*i*+1_) are fixed on the target trace; inner control points *B*_1_ and *B*_2_ (purple filled circles) are set by the Catmull-Rom formula using the neighboring anchors *P*_*i−*1_ and *P*_*i*+2_ (dim). Arrows illustrate the formula vector (e.g. (*B*_3_ − *P*_*i−*1_)*/*6 at *P*_*i−*1_), which equals the corresponding handle arm. Dim segments on either side provide continuity context. Dashed lines show residuals between the initial curve (blue) and the target. **(c)** After gradient-descent image fitting the inner control points shift and the curve closely follows the target.

### Bézier Curve Implementation

Each segment *i* connecting anchors *P*_*i*_ and *P*_*i*+1_ is a cubic Bézier curve with four control points, see the single-segment example in Fig 2:

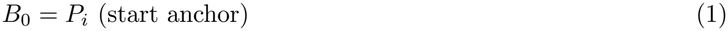

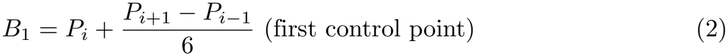

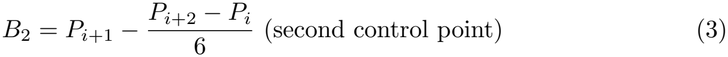

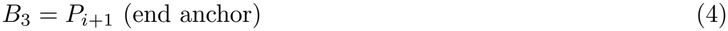

The inner control points *B*_1_ and *B*_2_ encode the tangent direction at each anchor; the factor of 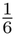 combines two contributions with distinct origins. A cubic Bézier curve is defined by the Bernstein polynomial

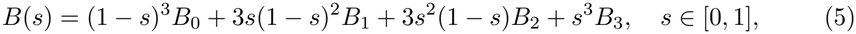

whose derivative at the start point (*s* = 0) is *B*^*′*^(0) = 3(*B*_1_ − *B*_0_). To impose a desired tangent **t** at *P*_*i*_ we therefore require *B*_1_ = *P*_*i*_ + **t***/*3: the 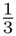 factor is exact, a direct consequence of the cubic Bernstein basis. Following Catmull and Rom [16], the tangent is estimated from the neighboring anchors as the central difference **t** = (*P*_*i*+1_ − *P*_*i−*1_)*/*2, and combining with the 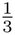 factor yields *B*_1_ = *P*_*i*_ + (*P*_*i*+1_ − *P*_*i−*1_)*/*6, with *B*_2_ = *P*_*i*+1_ − (*P*_*i*+2_ − *P*_*i*_)*/*6 by symmetry. The resulting Bézier chain is a Catmull–Rom spline: the central difference is a second-order accurate estimate of the tangent when anchors are evenly spaced, and a coarser one when anchor spacing is uneven, since equal parameter increments are assumed regardless of the actual inter-anchor distances. This gives the curve a smooth, kink-free appearance at every join (Fig 2).

#### Fold-back risk

The Catmull–Rom tangent magnitude scales with the half-span (*P*_*i*+1_ − *P*_*i−*1_)*/*2; when a narrow segment is flanked by much wider ones, the resulting tangent can be so large that the curve overshoots and folds back on itself. This risk is higher in configurations where one anchor is placed considerably closer to its neighbors than the adjacent segments are to each other (specifically, when the half-span exceeds roughly five times the segment length). Users who observe such behavior can correct it by dragging the offending Bézier handle inward to shorten the tangent, or by inserting an additional anchor to reduce the span asymmetry.

#### Endpoint boundary conditions

At the endpoints, where one neighbor is absent, the missing predecessor or successor is set equal to the endpoint itself (endpoint duplication). This reduces Eqs (2)–(3) to a one-sided estimate: the curve leaves and arrives along the direction of the terminal chord.

#### Manual handle editing

When the user drags a control point manually, the opposite control point is automatically adjusted to maintain collinearity with the anchor, preserving smooth joins. This constraint can be toggled per-anchor to allow asymmetric handles for sharp transitions. An optional lock-lengths mode additionally maintains equal distances from anchor to both control points.

### Image-Based Curve Fitting

Classical approaches to fitting cubic Bézier curves to digitized traces include recursive least-squares fitting methods [5] as well as local-control geometric approaches designed to avoid computationally expensive global optimization [17]. In **ddigitize**, after the initial Bézier chain is generated, a fitting algorithm refines the control points to match the underlying trace in the image via automatic color detection and stroke-center alignment.

#### Automatic color detection

Rather than requiring the user to specify the curve color, **ddigitize** automatically estimates the target color from image pixels surrounding the anchor points. For each anchor, the closest non-background pixel within a 10 px radius is located; proximity (not darkness) is used as the selection criterion so that the geometrically nearest colored pixel is chosen even where two differently colored curves overlap. A brightness gradient walk then descends from this initial pixel toward the locally darkest neighbor to reach the stroke center and obtain a purer color sample.

Pixels with brightness above 220 (near-white background) or below 25 (near-black frame and axis lines) are excluded throughout. The low-brightness exclusion means that for black or very dark curves the algorithm falls back to the nearest-dark-pixel fallback described in the coarse-to-fine step below; the tool therefore targets the geometric locus of the trace rather than its absolute darkness. Per-anchor color samples are clustered in RGB space (distance threshold 80); the largest cluster wins, and its members are averaged to yield the detected target color. The path’s display color is not modified by this process.

One limitation of this approach is that when two curves share the same (or very similar) color, the detected target color is ambiguous. In that case the user should place anchors so that each anchor is closest to the intended curve; if the fit still follows the neighboring curve, it can be corrected by moving anchors, adding anchors, or adjusting the control handles.

#### Coarse-to-fine gradient descent

The two inner control points *B*_1_ and *B*_2_ of each segment are optimized in pixel coordinates; as each is a 2D point, this gives four free scalar parameters per segment. Anchor points *B*_0_ and *B*_3_ are held fixed throughout.

At each iteration, 30 parameter values *t*_*k*_ are sampled uniformly in [0, 1], giving curve points *B*(*t*_*k*_). For each sample, the algorithm searches a circular neighborhood of decreasing radius for the nearest pixel whose color matches the detected target color (Euclidean RGB distance below a threshold of 80); call this pixel **q**_*k*_. The target pixels are held fixed during each gradient step and searched again at the next iteration. If no color-matching pixel is found, the nearest dark pixel (brightness *<* 100) is used as a fallback.

The optimizer runs three full rounds. Within each round, four passes with progressively tighter search radii (30, 20, 10, 5 pixels) and decreasing learning rates (0.4, 0.3, 0.2, 0.1) each execute 20 gradient steps, for 240 gradient iterations per round (720 total). A final tight-refinement pass (radius 5 px, learning rate 0.05, 20 steps) is applied after all rounds. Between rounds, and again after the final pass, anchor points are snapped to the stroke center using the spoke algorithm described below.

Gradients are computed analytically from Eq. (5). Because the curve is linear in *B*_1_ and *B*_2_, the derivative of *B*(*t*_*k*_) with respect to each control point is simply its Bernstein basis polynomial: *∂B/∂B*_1_ = 3*t*_*k*_(1 − *t*_*k*_)^2^ and 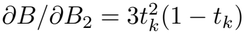.

Applying the chain rule to the squared-distance loss *ℒ* = Σ_*k*_ ∥*B*(*t*_*k*_) −**q**_*k*_∥^2^ then gives *∂ℒ/∂B*_1_ = Σ_*k*_ 2(*B*(*t*_*k*_) − **q**_*k*_) 3*t*_*k*_(1 − *t*_*k*_)^2^, and likewise for *B*_2_. After each segment is updated, tangent direction is re-matched at internal anchor joins by reflecting the outgoing handle of the preceding segment.

One limitation of the image-fitting loss is that it penalizes distance from the nearest color-matching pixel but does not penalize missed ink: curve points that happen to land exactly on the target trace incur zero loss regardless of how much of the trace is left uncovered. In practice this rarely matters when anchors are reasonably distributed, because the initial Catmull–Rom curve already passes close to the trace, and the coarse-to-fine passes then pull all sampled points onto it. However, in regions where the trace is very faint, broken, or partially occluded, the fitting may converge on a geometrically plausible but locally inaccurate solution; manual handle adjustment remains the intended correction mechanism in these cases.

#### Stroke center alignment: spoke algorithm

After gradient descent, each anchor is refined to the geometric center of the underlying stroke using a spoke-based approach.

Starting from the nearest color-matching pixel, which may land on the stroke edge due to anti-aliasing, *N* = 12 pairs of opposing rays are cast in equally spaced directions spanning 0–180^°^. Each ray walks outward pixel by pixel until it exits the color-matched region (using a generous threshold of 2 × 80 = 160 RGB units to avoid being blocked by slight color impurities at the stroke center). The midpoint of each opposing pair provides an estimate of the stroke center along that axis. These estimates are weighted by the inverse of the cross-sectional width: directions perpendicular to the stroke produce the narrowest cross-section and therefore the most accurate midpoint, while directions running parallel to the stroke are automatically down-weighted. The weighted average of all midpoints gives the final anchor position at the stroke center, regardless of which edge the initial nearest-match pixel landed on. After snapping, adjacent Bézier control points are translated by the same displacement to preserve the curve shape entering and leaving the anchor, and any handle that points more than 90^°^ away from the estimated curve tangent is flipped to the correct side.

### Point Insertion and Removal with Preservation

A key feature distinguishes **ddigitize** from existing tools: when users insert or remove points from a smooth curve, the system preserves unaffected portions rather than regenerating the entire curve.

#### For point removal

The system removes affected segments (those containing the deleted point) but maintains all control points in unaffected segments, including any manual handle adjustments.

#### For point insertion

The system splits only the affected segment, creating two new segments with interpolated control points, leaving all other segments unchanged.

This preservation ensures that manual adjustments are retained when anchor points are modified.

### Coordinate System Calibration

Users can define the data coordinate system by clicking two reference points on each axis (X and Y) and entering their known values. The system stores these calibration points and applies affine transformations during data export.

By default, the *x* data coordinate is interpolated from the horizontal pixel position between the two *x* reference points, and the *y* coordinate from the vertical pixel position between the two *y* reference points; axes running in either direction, including inverted *y*-axes, are handled. For figures with rotated axes, the **Tilted axes** option instead projects each point onto the direction of each calibrated axis and interpolates along it. Because the two projections are independent, this assumes that the axes are perpendicular to each other.

An alternative **scale bar mode** is activated by additionally clicking an origin point on the image. In this mode the two axis reference lines no longer define absolute coordinate positions; instead, each line defines only a scale factor (data-unit span divided by pixel length), and the origin click defines where (0, 0) lies. This is particularly useful for bar charts and other plots where a natural axis intersection is not visible or conveniently clickable: the user draws each reference line anywhere along a known scale on the image, then clicks the baseline of the bars as the origin.

A **relative origin** export option is also available: when enabled, the first anchor point of each trace is subtracted from all exported coordinates, so that each trace starts at (0, 0) in the output. This is useful when absolute axis position is less important than the shape or magnitude of a trace relative to its own starting point, for example when comparing the time courses of responses that begin at different baseline levels.

### Session Persistence and Workflow Resumption

To support multi-session workflows and collaborative digitization, **ddigitize** allows the current tracing session to be exported and later fully resumed. When data are exported as JSON, each path includes not only calibrated data coordinates but also its complete representation in image-pixel space: the pixel-space anchor positions (`pixel_points`) and, for smooth paths, the full Bézier control point array in pixel coordinates (`pixel_segments`).

A *Load session* button accepts a previously exported JSON file and reconstructs the full session state: the coordinate system is restored and all paths—including anchor positions, smooth Bézier curves, and color assignments—are recreated in image-pixel space. Because reconstruction operates in image-pixel coordinates rather than in calibrated data coordinates, the user can immediately continue editing, add further traces, or re-export without re-calibrating the axes. This allows interrupted digitization work to be resumed across sessions, extraction files to be shared between collaborators, and previously digitized figures to be extended with additional traces.

### Multi-Path Support

Users can create multiple independent paths within a single image, each with its own color (automatically assigned or user-selected) and curve type (straight or smooth Bézier). An existing path can be duplicated with a single button click, inserting a copy directly below the original. The copy inherits all anchor points, Bézier segments, and color and can be independently adjusted, making it straightforward to digitize a family of related curves by fitting one representative trace and refining copies for each remaining curve. The background image can be hidden to inspect the extracted curves in isolation and verify how they will appear when plotted outside of **ddigitize**.

### Synthetic Figure Generation for Automated Method Comparison

To evaluate automated line chart parsing methods under conditions representative of electrophysiological data, we generated a set of synthetic multi-curve figures. Figures were produced in three visual styles: *color* (distinct solid colors on a white background), *bw* (grayscale with varied line styles: solid, dashed, or dotted, to aid differentiation), and *bw_solid* (grayscale with uniform solid line styles, mimicking single-color recordings). Curve counts of 1, 2, 4, 8, and 12 were used, giving five curve counts per style.

Three curve families were used to span a range of visual overlap (giving a total of 45 figures). All curves were evaluated at 500 evenly spaced points for *t* ∈ [0, 10] without added noise, and plotted with a line width of 1.8 pt in a 6 × 4 inch figure saved at 150 dpi. For a figure with *n* curves, indexed *i* = 1, … , *n*, each parameter below that is given as a range was spaced evenly over that range.

- *Well-separated* : sigmoid steps confined to separate horizontal bands, so that the curves never overlap,

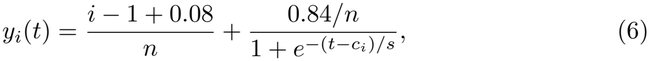

with step centers *c*_*i*_ from 1.5 to 8.5 (the lowest band steps first) and steepness *s* = 0.36, 0.33, 0.31, and 0.30 for *n* = 2, 4, 8, and 12.
- *Partial overlap*: alpha functions that all start at *t* = 0 but differ in time constant and peak amplitude, so that the curves cross,

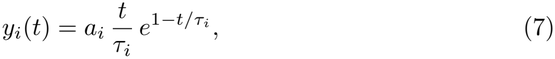

which peaks at *a*_*i*_ at *t* = *τ*_*i*_, with *τ*_*i*_ from 1.5 to 7.0 and *a*_*i*_ from 1.0 to 0.5.
- *Heavy overlap*: exponential decays with similar amplitudes and time constants, which overlap most near *t* = 0,

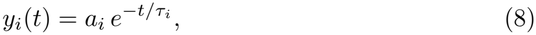

with *τ*_*i*_ from 1.5 to 3.45 and *a*_*i*_ from 1.0 to 0.88.

The single-curve figures used one curve from each family: a sigmoid from 0 to 1 with *c* = 5 and *s* = 0.5, an alpha function with *τ* = 2 and *a* = 1, and an exponential decay with *τ* = 2 and *a* = 1.

Representative examples from each curve family and visual style are shown in Fig 3. All generated figures and the generation script (`generate_figures.py`) are included in the code repository (see Supporting information) as well as in the S2 File.

**Fig 3.**
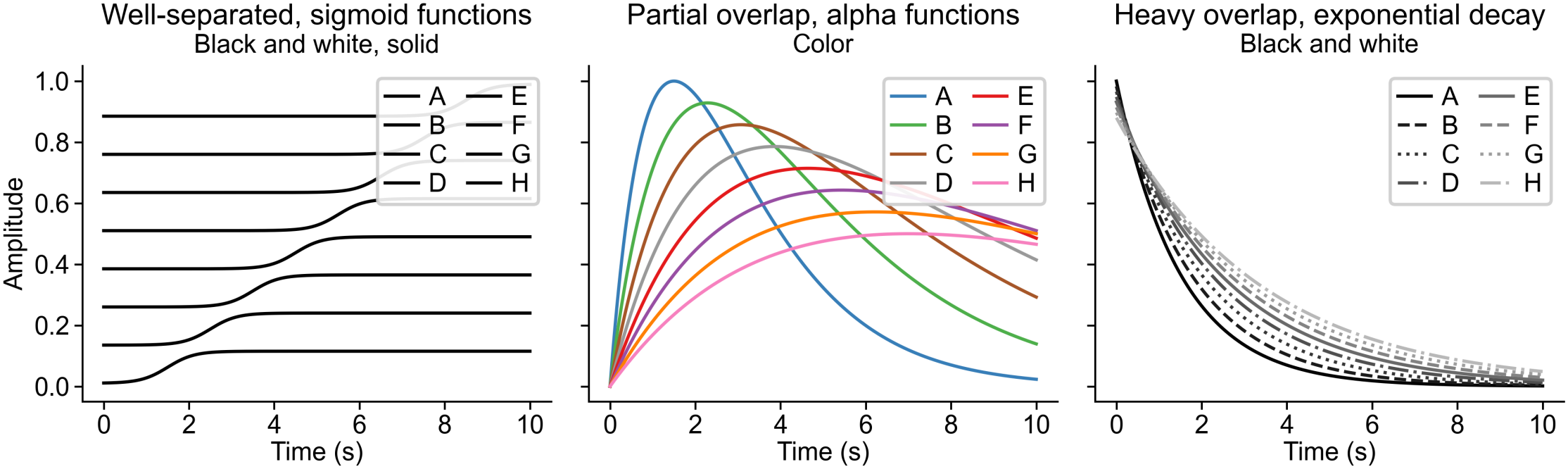
Representative synthetic figures from each curve family. All figures shown here and used for the automated-method benchmarks were generated programmatically from known mathematical functions (Eqs (6)–(8)). Left: well-separated sigmoid functions (BW solid style, 8 curves). Center: partial-overlap alpha functions (color style, 8 curves). Right: heavily overlapping exponential decay curves (BW style, 8 curves). Each family was generated in three visual styles (color, BW dashed, BW solid) and at five curve counts (1, 2, 4, 8, 12), yielding 45 figures in total.

### Synthetic Example Figures

The example figures used to demonstrate and evaluate **ddigitize** (Figs 4–6) are synthetic. They were generated with Matplotlib from the functions below, using the parameters in S1 Table; the script (`generate_example_figures.py`) is included in the code repository. All five example figures are in color. The images as they were traced are shown in S1 Fig; together with the **ddigitize** sessions and WebPlotDigitizer projects, they are provided in the `example_figures` folder of the code repository. Gaussian noise with a fixed random seed was added to each trace, except the dose-response curves, to resemble recorded data (standard deviation 0.5 mV for action potentials, 0.5 pA for Na^+^ currents, 0.015 for calcium imaging, and 0.07 for local field potentials). When tracing accuracy is evaluated, the true curves are the functions without the added noise.

**Fig 4.**
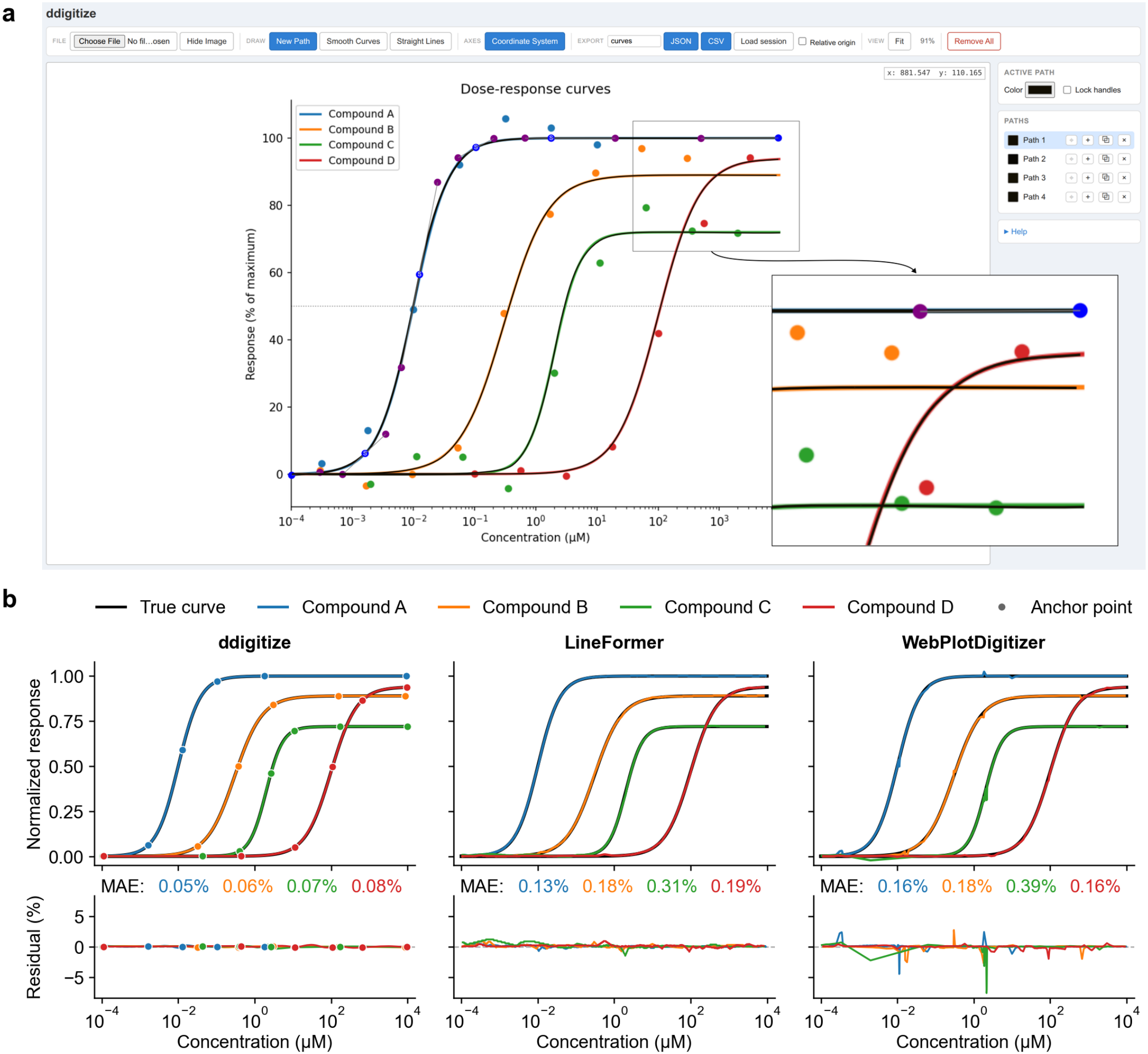
Comparison of tracing methods on the dose-response example. **(a)** Synthetic figure with four traces (Compounds A–D, color; Eq (9), parameters in S1 Table) loaded into **ddigitize** and fitted with smooth Bézier paths (black lines, overlaying each colored curve). The active path (Path 1, Compound A, highlighted in the sidebar) shows the user-placed anchor points (blue circles; “S” marks anchors with symmetric handles, which stay aligned when one of them is moved) and Bézier handles (purple dots). Inset shows a zoomed-in version of the corresponding tracing area (not part of **ddigitize). (b)** Top: traces from each tool (colored) over the true Hill curves (black), with the response normalized so that 100% equals 1; dots mark **ddigitize** anchor points (6–7 per curve). Bottom: signed residuals (tool minus true curve), with per-curve MAE, in % of the normalized response range. Residual spikes in the WebPlotDigitizer traces occur mainly where data markers of the same color touch or lie close to the curve.

**Fig 5.**
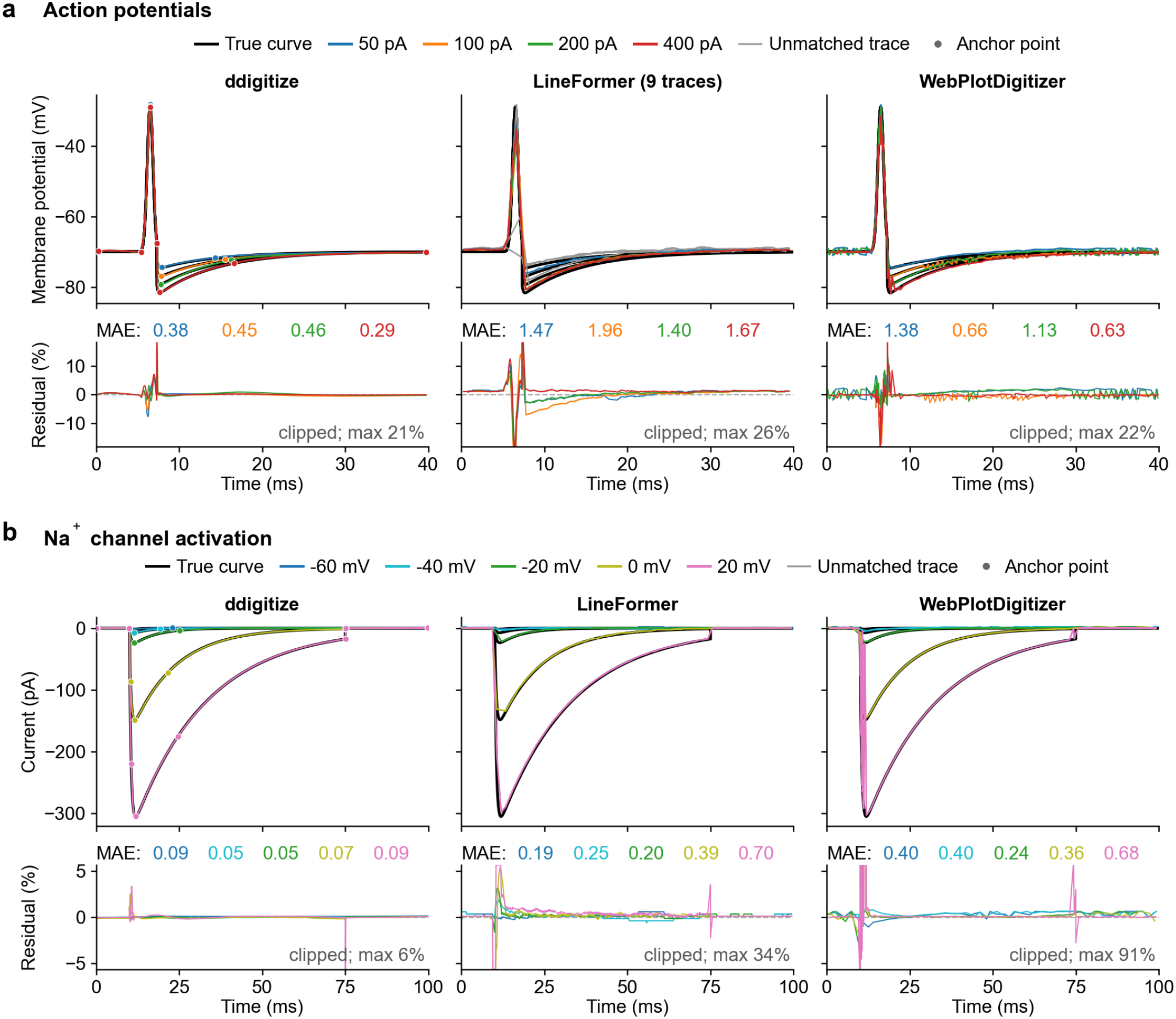
Comparison of tracing methods on the electrophysiology example. **(a)** Action potentials evoked by four injected currents. **(b)** Na^+^ currents at five test-pulse potentials. Columns show **ddigitize**, LineFormer, and WebPlotDigitizer traces (colored) over the true curves of the synthetic figure (black; smooth generating functions without the added noise, Eqs (10) and (11) with the parameters in S1 Table), with anchor points for **ddigitize**; LineFormer traces that could not be matched to a curve are shown in gray. Lower rows show the signed residual (trace minus true curve) and the per-curve MAE, both in percent of the y-range of the true curves; residuals beyond the axis limits are clipped, with the maximum given. Each trace is evaluated only over the x-range it covers.

**Fig 6.**
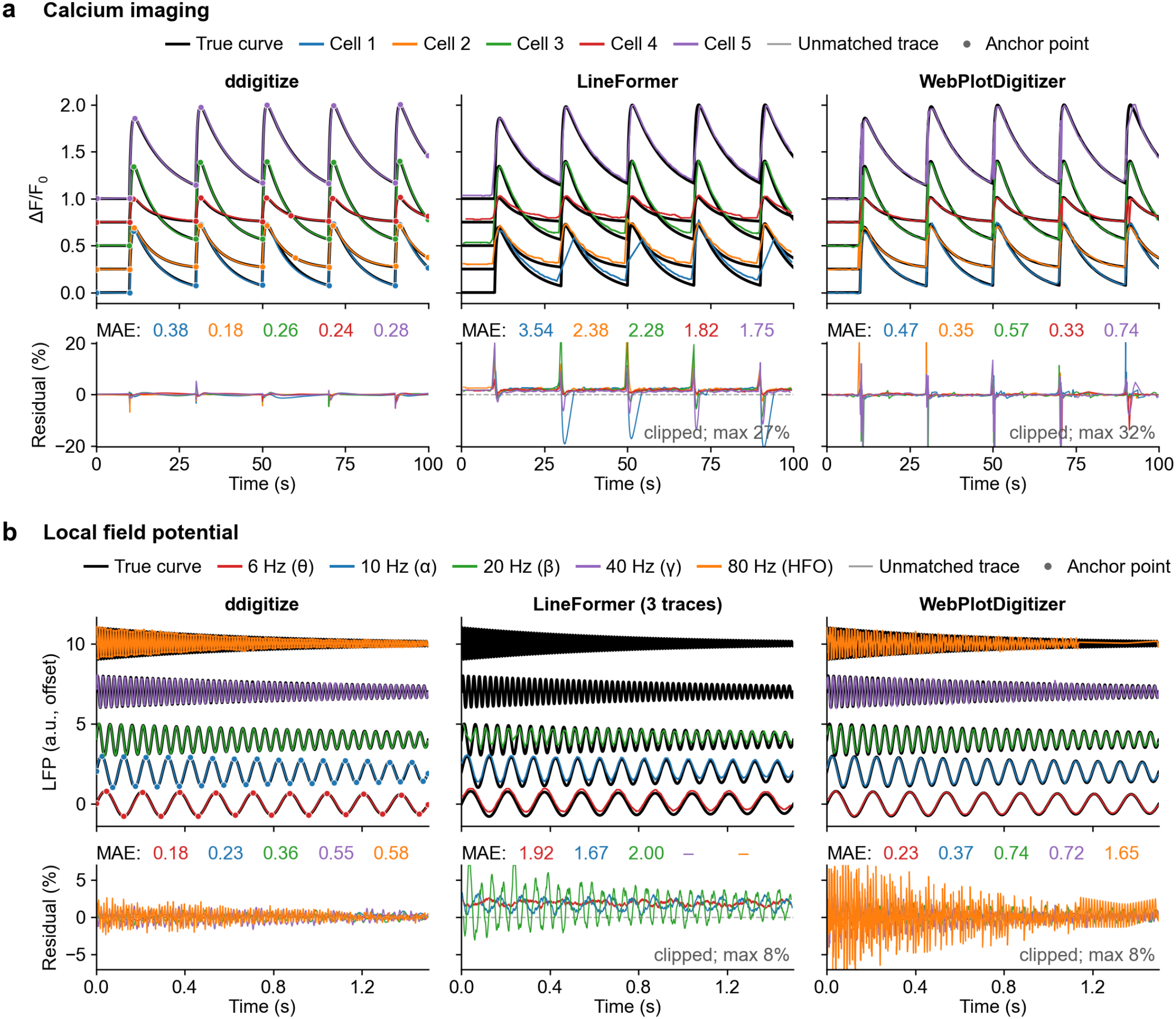
Comparison of tracing methods on the time-series example. **(a)** Calcium imaging of five neurons across five stimulations. **(b)** Local field potentials in five frequency bands. True curves are given by Eqs (12) and (13) with the parameters in S1 Table; layout as in Fig 5. LineFormer detected three of the five local field potentials; missing curves are marked “–”.

*Dose-response curves* (Fig 4) follow the Hill equation

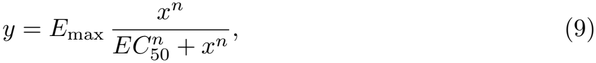

plotted for concentrations *x* from 10^*−*4^ to 10^4^ *µ*M on a logarithmic axis. Each curve is accompanied by nine data points, spaced evenly in log *x* over three decades on either side of *EC*_50_ and displaced vertically by Gaussian noise (standard deviation 4% of maximum response).

*Action potentials* (Fig 5a, S1 Fig) consist of a Gaussian spike followed by an exponentially decaying afterhyperpolarization,

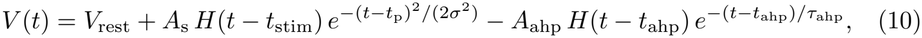

where *H* is the Heaviside step function, *V*_rest_ = −70 mV, *t*_stim_ = 5 ms (stimulus onset), *A*_s_ = 41 mV, *t*_p_ = 6.5 ms, *σ* = 0.35 ms, *t*_ahp_ = 7.3 ms, and *τ*_ahp_ = 7 ms. The spike term is thus zero before the stimulus onset, and the afterhyperpolarization starts with a step at *t*_ahp_. The four traces differ only in *A*_ahp_.

*Na*^+^ *currents* (Fig 5b, S1 Fig) are zero outside the voltage step, which lasts from *t*_on_ = 10 ms to *t*_off_ = 75 ms. During the step,

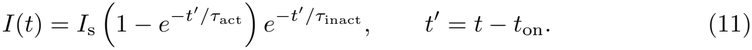

*Calcium imaging* traces (Fig 6a, S1 Fig) are the sum of identical responses to five stimuli at *s*_*k*_ = 10, 30, 50, 70, and 90 s,

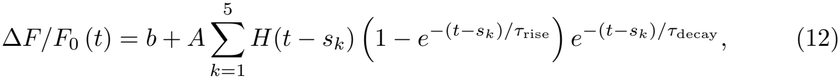

with *τ*_rise_ = 0.5 s for all cells.

*Local field potentials* (Fig 6b, S1 Fig) are damped sinusoids, shifted vertically by an offset *c*,

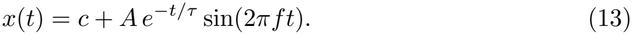

### Accuracy Evaluation

All tracing methods, manual and automated, were scored against the true curves with the same procedure. Each trace was compared with a true curve only over the trace’s own *x*-range, without extrapolation, and its coverage was defined as the fraction of the curve’s *x*-range spanned by the trace. A trace covering less than 50% of a curve was not paired with that curve. Traces and curves were then paired one-to-one by minimizing the total MAE (Hungarian algorithm, `scipy.optimize.linear_sum_assignment`); traces left unpaired were counted as extra (over-detections or fragments), and curves left unpaired as missing. MAE is expressed as a percentage of the *y*-range of the true curves.

### Declaration of generative AI and AI-assisted technologies

During the preparation of this work, the authors used Claude Code to assist with code optimization and development of the **ddigitize** web application. Additionally, Claude, ChatGPT, and Gemini were used to refine the language, structure, and readability of the manuscript. After using these tools, the authors reviewed and edited the content as needed and take full responsibility for the integrity and accuracy of the publication.

## Results

### Tool Capabilities

**ddigitize** successfully extracts data from various scientific plot types, including figures with multiple curves: dose-response curves (Fig 4), electrophysiology recordings (Fig 5), and time-series data (Fig 6). For the dose-response example, we compared the traces from **ddigitize**, LineFormer, and WebPlotDigitizer with the true generating curves (Fig 4b; see Methods for the functions and parameters of all example figures). All three methods recovered the four curves with low average error: MAE averaged over the four curves was 0.07% for **ddigitize**, 0.20% for LineFormer, and 0.22% for WebPlotDigitizer. Maximum deviations differed more (0.4%, 1.5%, and 7.6%, respectively); for WebPlotDigitizer, the largest deviations occurred mainly where data markers of the same color touch or lie close to the curve. We made the same comparison for the four panels of the electrophysiology and time-series examples (Figs 5 and 6), using the smooth generating functions, without the added noise, as reference. Mean MAE was 0.39%, 0.07%, 0.27%, and 0.38% for **ddigitize** (action potentials, Na^+^ currents, calcium imaging, and local field potentials, respectively), 1.62%, 0.35%, 2.35%, and 1.86% for LineFormer, and 0.95%, 0.42%, 0.49%, and 0.74% for WebPlotDigitizer. LineFormer split the four action potentials into nine traces and detected only three of the five local field potentials; its MAE is computed over the traces that could be matched to a curve. For all three methods, the largest deviations occurred at abrupt changes, such as stimulus onsets and the step at the start of the afterhyperpolarization.

To verify that the extracted traces can support quantitative downstream analysis, we fitted the Hill equation (Eq (9)) to each of the four traces exported from Fig 4. Fits were performed in Python using `scipy.optimize.curve_fit` directly on the exported data points. Recovered parameters agreed closely with the true generating values (Table 1), with a mean EC_50_ error of 0.0005 ± 0.0002 log_10_ units (∼0.1%) across the four compounds.

**Table 1.** Hill equation parameters recovered from ddigitize-extracted traces. True values are the parameters used to generate the dose-response figure (S1 Table). Fit values were obtained by least-squares fitting to the exported `xy_values`. Δ log_10_(EC_50_) is the absolute error in log_10_ units.

| Compound | True EC<sub>50</sub> (*μ*M) | Fit EC<sub>50</sub> (*μ*M) | Δ log<sub>10</sub> | True *n* | Fit *n* | True *E*<sub>max</sub> (%) | Fit *E*<sub>max</sub> (%) |
|---|---|---|---|---|---|---|---|
| A | 0.010 | 0.00998 | 0.0009 | 1.50 | 1.50 | 100 | 100.0 |
| B | 0.30 | 0.300 | 0.0003 | 1.20 | 1.20 | 89 | 89.0 |
| C | 2.0 | 2.001 | 0.0003 | 2.00 | 1.98 | 72 | 72.0 |
| D | 100 | 100.1 | 0.0006 | 1.30 | 1.29 | 94 | 94.1 |

### Evaluation of automated tracing methods

To assess the applicability of recent automated extraction methods to electrophysiological-style recordings, we evaluated LineFormer [14]—a state-of-the-art instance segmentation approach for line chart parsing—on the synthetic test set described in the Methods (Figs 7–9 show results from these fully synthetic figures). We also evaluated LineEX [13], a keypoint-based alternative; its performance was no better than LineFormer on our test set, and in several conditions was worse, so we report LineFormer results as representative. ChartLine [15], a pixel-level segmentation approach, could not be evaluated as no trained model or inference code was made publicly available by the authors. Experiments covered all 45 figures (three visual styles × five curve counts × three overlap conditions). Detection counts and mean absolute error (MAE) were recorded for each figure (Fig 7); annotated per-image tracings are provided as supplementary material (S2 File). LineFormer tracings of the example data, compared with **ddigitize** and WebPlotDigitizer, are shown in Fig 4 (dose-response curves) and in Figs 5 and 6 (electrophysiology and time-series recordings).

**Fig 7.**
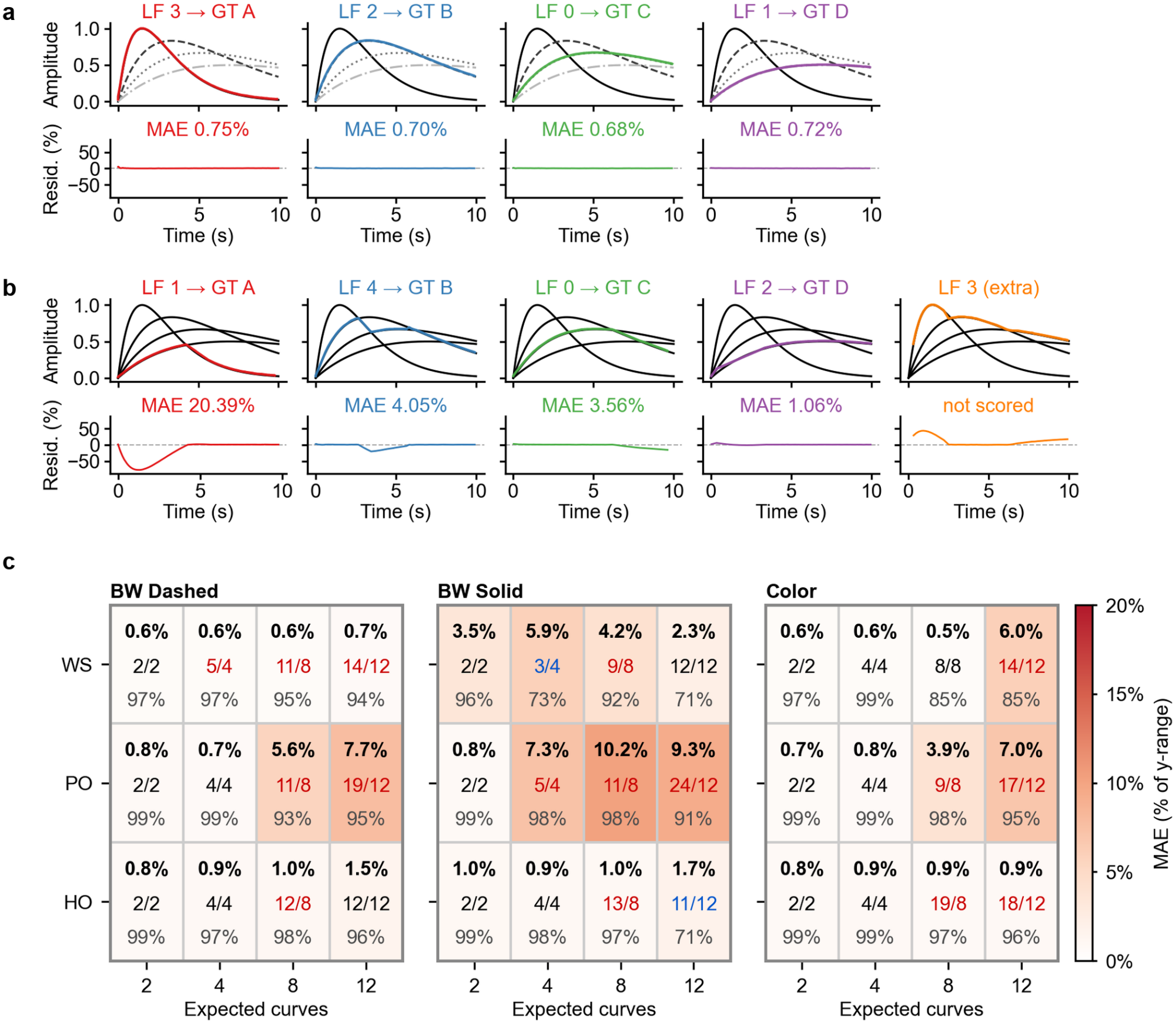
LineFormer tracing accuracy on the synthetic test set. (a–b). Representative tracing examples for a four-curve partial-overlap figure (alpha-function waveforms, curves A–D). Each column shows one LineFormer trace (colored) overlaid on the four ground-truth curves; residuals below indicate deviation from the ground-truth curve paired with the trace (Methods, Accuracy Evaluation), with the mean absolute error (MAE) annotated. **(a)** BW dashed version: four of four expected curves were detected and traced with low residuals. **(b)** BW solid version: five lines were detected (one over-detected), and residuals are larger, reflecting trace-switching near crossing regions. The extra trace (right) is shown against its nearest curve and is not scored. **(c)** MAE heatmap across all 36 figures with two or more traces (three visual styles × four curve counts × three overlap conditions: WS = well-separated, PO = partial overlap, HO = heavy overlap). Each cell shows mean MAE as a percentage of the y-axis range (bold) and, in small text, the detected/expected curve count (red = over-detected, blue = under-detected, black = correct) and the mean coverage of the expected curves (missing curves count as 0%). Color encodes MAE from white (accurate) to dark red (high error). MAE is highest under partial overlap (up to 10.2%) and remains low under heavy overlap (at most 1.7%), where neighboring curves lie close together. See the S2 File for the complete set of LineFormer tracings.

We note that published automated methods use heterogeneous and mutually incompatible evaluation protocols: pixel-level F-measures evaluated at optimal dataset and image scales [15], Object Keypoint Similarity-based precision–recall [13], or calibrated data-value error measures based on point-wise differences [14]. These metrics are designed for different tasks (pixel segmentation, keypoint detection, and data-value accuracy, respectively) and cannot be directly compared across methods. Rather than adopting any single published protocol, we therefore assessed performance using the number of curves detected (testing whether curve identity can be established at all), MAE relative to the known ground-truth curves (testing extraction accuracy where detection succeeded), and coverage (testing whether each curve was traced over its full extent), scored as described in Methods (Accuracy Evaluation).

#### Detection count

Detection accuracy was reliable only at low curve counts. At two curves, all nine style–overlap combinations were correct. At four curves, six of nine were correct; the exceptions were BW dashed in the well-separated condition (5 detected), BW solid in the well-separated condition (3 detected), and BW solid in the partial-overlap condition (5 detected). At eight curves, only the color style in the well-separated condition returned the correct number; all other combinations were over-detected. At twelve curves, two of nine were correct (BW dashed, heavy overlap; BW solid, well separated), one was slightly under-detected (BW solid, heavy overlap; 11 detected), and the remaining six were over-detected (Fig 7; raw tracings in S2 File).

The largest over-detection occurred for BW solid in the partial-overlap condition at twelve curves (24 detected, +12), followed by the color style in the heavy-overlap condition at eight curves (19 detected, +11).

#### Interpretation

The pattern of failures identifies partial overlap as the most severe failure condition in our test set for instance-segmentation approaches. Because each overlap condition uses a different curve family (Eqs (6)–(8)), overlap is confounded with curve shape: the alpha functions rise steeply, so their crossings are steep, and part of the difficulty in the partial-overlap condition may reflect this shape rather than the degree of overlap alone. At intermediate overlap, curves cross without merging, and the local pixel pattern at each crossing is visually ambiguous—consistent with either two separate curves or a single compound stroke. The LineFormer model responds by generating spurious instances at crossing points or stitching segments from neighboring curves, producing high MAE even when detection counts are close to correct. In the heavy-overlap condition, inspection of the raw tracings (S2 File) shows that the tracer still crosses between neighboring curves even though MAE remains low (at most 1.7%), because heavily overlapping exponential decays run close together and switching between them produces only small deviations. Human observers avoid these failure modes by exploiting the global continuity of each trajectory, associating the initial transient with its corresponding recovery phase without ambiguity. Current instance-segmentation models lack this contextual integration.

**ddigitize** addresses these limitations through a human-in-the-loop approach in which the user identifies each curve visually and places anchor points along it, establishing curve–instance correspondence explicitly rather than inferring it from local image features. This makes it particularly suitable for densely overlapping electrophysiological recordings where automated methods remain unreliable.

### Comparison with Existing Tools

#### Compared to metaDigitise [6]

metaDigitise is optimized for extracting discrete descriptive statistics (means, SDs, correlations) from bar, box, scatter, and histogram plots. It does not support line or curve extraction; Pick et al. recommend treating continuous traces as scatter plots and clicking along them manually. It also lacks zoom capability. **ddigitize** addresses an entirely different use case: the extraction of continuous biological traces where the curve shape itself is the data.

#### Compared to WebPlotDigitizer [7]

WebPlotDigitizer is browser-based and supports manual tracing by clicking along a curve, as well as a “line extraction” mode that uses pixel-intensity following to automatically trace dark regions. The latter produces a dense, potentially noisy point cloud that approximates the trace and works well for well-separated traces with distinct colors, but is less effective for overlapping traces, black-and-white plots, and plots containing multiple traces of the same color. When tracing the benchmark figures, we found the pen-guided automatic mode effective, and the fit could have been improved further by adjusting individual points after the automatic extraction. With many curves, however, it was difficult to keep track of which curves had already been traced, because only the points of the currently selected dataset are shown.

#### Compared to PlotDigitizer [9]

PlotDigitizer is a browser-based tool that supports a wide range of plot types (e.g., XY, bar, pie, polar, ternary, and maps) in its free online version. Like WebPlotDigitizer, it returns discrete calibrated points rather than a smooth mathematical representation; there is no Bézier fitting and no editable control handles. Automatic curve-tracing algorithms (skeleton detection, edge detection, and others) are available only in the paid Pro version, which also adds histogram support, offline desktop access, and advanced export options.

#### Compared to DataThief [10]

DataThief III is a desktop Java application (first released 1995) for recovering numerical data from graph images via color-based automatic tracing. The output is a dense point sequence with no smooth curve representation. The software was officially retired in 2025.

#### Compared to Engauge Digitizer [11]

Engauge Digitizer is a free, open-source desktop application that offers a smooth curve mode in which the user’s digitized points are connected by an interpolating cubic spline, represented internally as a chain of cubic Bézier segments. This makes it the closest existing alternative to **ddigitize** in terms of curve representation. However, Engauge’s smooth mode exposes no control handles: the spline passes through the user’s clicks but cannot be adjusted between them, so improving the fit requires placing additional digitized points; in our experience, this was quick and easy. Additionally, Engauge performs no image-based fitting: the curve is not automatically pulled toward the underlying pixel trace. These two properties—automatic image fitting and directly editable Bézier handles—are the central practical differences from **ddigitize**, in addition to Engauge being a native desktop application rather than a browser-based tool. In practice, Engauge also often requires the image to be pre-processed: its standard axis calibration needs three reference points whose *x* and *y* coordinates are both known. Many figures contain no such points, so axes or tick marks must first be added in an external image editor before tracing can begin, and for figures with only scale bars this may not be possible at all. When tracing the benchmark figures, this pre-processing step was the main practical drawback of Engauge. **ddigitize**, in contrast, can be calibrated directly from scale bars (see Methods).

GraphClick [18] is a macOS desktop digitizer, originally commercial (2004–2012), that was released as open source in 2026 with an update for current macOS versions. It supports automatic point detection along curves, but like the other tools its output is a set of discrete calibrated points without a smooth curve representation.

To illustrate the practical accuracy difference between approaches, we compared **ddigitize**, Engauge Digitizer, and WebPlotDigitizer on the four-curve synthetic figures in the BW solid style, one for each curve family (Eqs (6)–(8) with *n* = 4), using both three and five user-placed points per curve. **ddigitize** traces were evaluated in straight-line, smooth, and smooth-with-handle-adjustment modes; Engauge exported its cubic spline interpolation, sampled at evenly spaced *x* values (every 5 screen pixels), with straight lines between the exported points; WebPlotDigitizer used its pen-guided automatic tracing mode, in which the user first draws a rough path along each curve with the pen tool and then applies the automatic pixel-intensity tracer to digitize points along it; no axis rotation was applied during calibration. Accuracy was quantified as mean absolute error (MAE) relative to the true generating function, evaluated on a dense grid and scored as described in Methods (Accuracy Evaluation); all manual traces covered at least 98% of their curve. Results for the partial-overlap figure are shown in detail in Fig 8. Note that Engauge Digitizer requires explicit axis reference points to be visible in the figure for coordinate calibration; the figure used for Engauge was therefore manually pre-processed to add tick marks at *x* ∈ {0, 10} and *y* ∈ {0, 1} before digitization.

**Fig 8.**
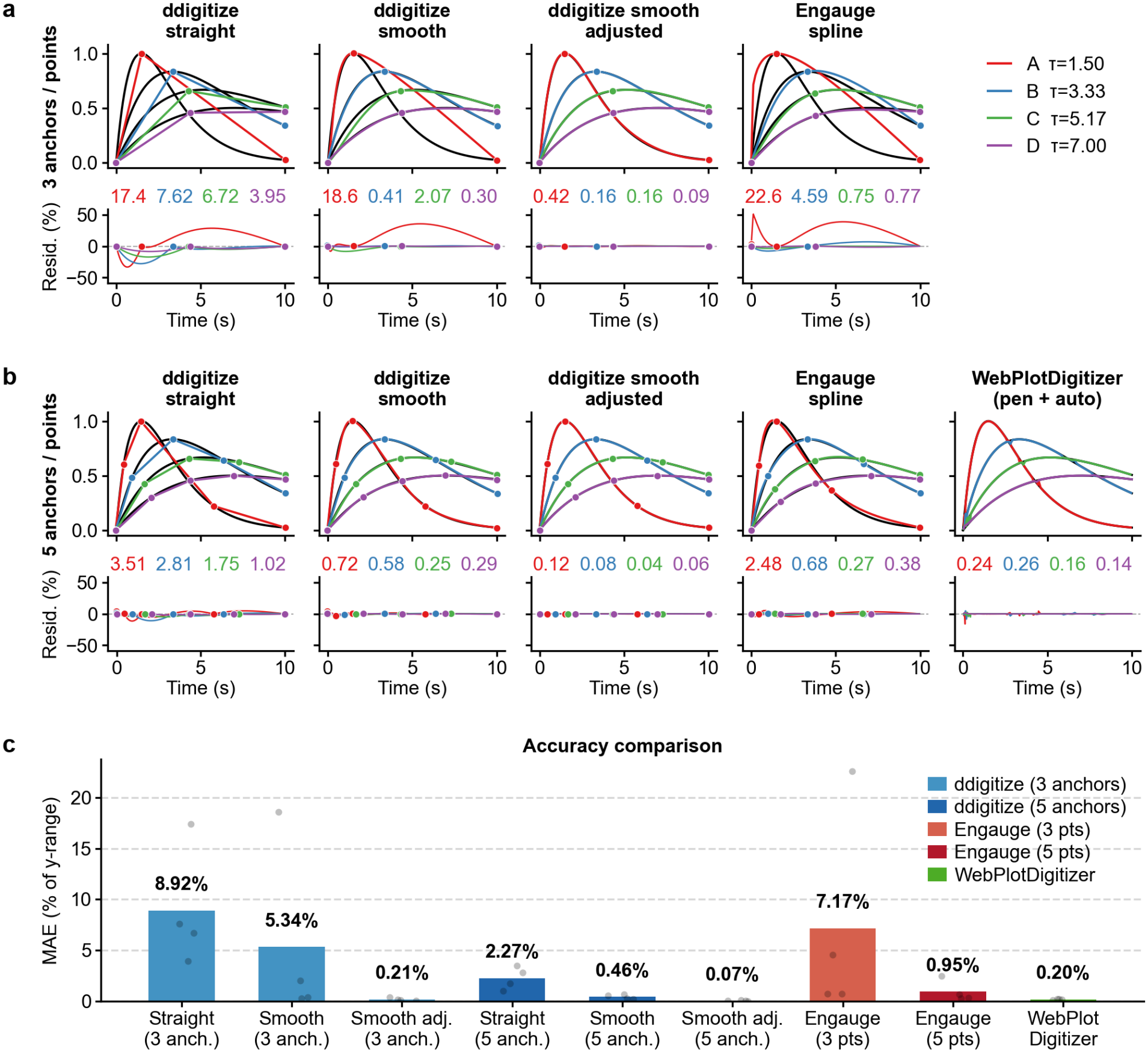
Accuracy benchmark on a partial-overlap synthetic figure (four alpha-function curves). True curves follow Eq (7) with *τ*_*i*_ = 1.5, 3.33, 5.17, and 7.0 and *a*_*i*_ = 1.0, 0.83, 0.67, and 0.5. **(a)** Three anchor points per curve: true curves (black solid) overlaid with each tool’s output (colored); dots mark user-placed anchor positions. Bottom panels show signed residuals (tool output minus true curve), with the per-curve MAE above each panel. **(b)** Five anchor points per curve, same layout, now including WebPlotDigitizer (pen + auto). **(c)** Mean MAE per tool and anchor count; individual dots show per-curve variability. **ddigitize straight**: piecewise-linear interpolation between anchors. **ddigitize smooth**: Bézier curve fit with default anchor placement. **ddigitize smooth adjusted**: Bézier curve fit after repositioning anchors using the interactive handles. **Engauge spline**: cubic spline interpolation through clicked points. **WebPlotDigitizer (pen + auto)**: user-drawn pen paths followed by automatic pixel-intensity tracing. All errors are expressed as a percentage of the full y-axis range.

Mean MAE values for all three curve families (heavy overlap, partial overlap, and well separated) and both anchor counts are summarized in Fig 9. To test the tools on denser figures, the 12-curve figures of all three curve families (BW solid style) were also traced with five points per curve (S2 Fig). Every tool traced all 12 curves in all three figures. The mean MAE (heavy overlap, partial overlap, and well separated, respectively) was 0.19%, 0.11%, and 0.06% for **ddigitize** smooth with handle adjustment, 0.94%, 0.49%, and 0.40% for the smooth mode, and 1.78%, 2.40%, and 0.20% for the straight-line mode, compared with 0.48%, 0.66%, and 0.31% for Engauge Digitizer and 1.13%, 0.88%, and 0.11% for WebPlotDigitizer. On the same figures, LineFormer returned 11, 24, and 12 traces, with a mean MAE of 1.7%, 9.3%, and 2.3% (Fig 7c). All tracing files (**ddigitize** sessions, Engauge Digitizer projects and exports, and WebPlotDigitizer projects) are provided in the code repository.

**Fig 9.**
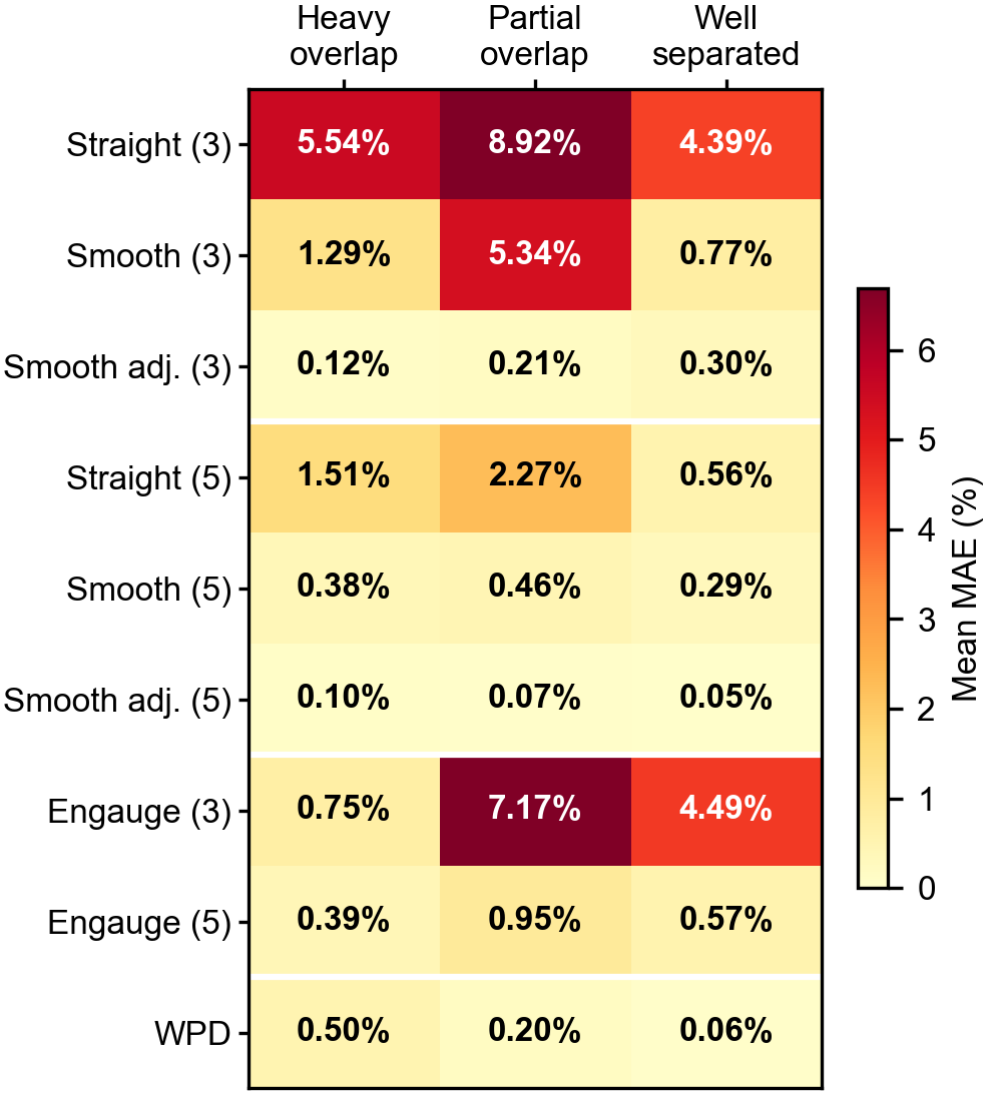
Mean MAE across all benchmark conditions. Each cell shows the mean absolute error (percentage of y-range) for one tool–anchor-count combination (rows) and overlap condition (columns), averaged over the four curves in each figure.

As an additional control, we doubled the sampling density of the straight-line traces by inserting one point, placed exactly on the true curve, midway in *x* between each pair of anchors (3 to 5 and 5 to 9 points per curve). With three original anchors, the denser polyline gave a mean MAE of 1.48%, 2.22%, and 1.79% (heavy overlap, partial overlap, and well separated, respectively), compared with 1.29%, 5.34%, and 0.77% for the smooth mode and 0.12%, 0.21%, and 0.30% for the smooth mode with handle adjustment. With five original anchors, the corresponding values were 0.39%, 0.81%, and 0.16% for the denser polyline, 0.38%, 0.46%, and 0.29% for the smooth mode, and 0.10%, 0.07%, and 0.05% with handle adjustment. Smooth curves without manual adjustment were thus comparable to, but not consistently better than, a polyline with nearly twice as many points, whereas smooth curves with adjusted handles were more accurate in all conditions.

To isolate the contribution of automatic image fitting, we replaced the fitted control handles of the smooth traces with the initial Catmull–Rom handles computed from the same saved anchors (Methods). Because the saved anchors are the positions after stroke-center snapping, this removes the handle fitting only. Without image fitting, the mean MAE was 1.85%, 7.39%, and 4.50% with three anchors (heavy overlap, partial overlap, and well separated; with fitting 1.29%, 5.34%, and 0.77%), and 0.37%, 0.92%, and 0.36% with five anchors (with fitting 0.38%, 0.46%, and 0.29%). Image fitting therefore reduced the error in five of six conditions, most clearly when anchors were sparse, and made no difference for heavy overlap with five anchors.

## Discussion

### Filling a Gap in Digitization Tools

The central contribution of **ddigitize** is the combination of smooth cubic Bézier curves as the mathematical representation for digitized traces, automatic image-based fitting, and directly editable control handles. Most freely available tools reduce to pixel-tracing or point-to-point connection: the user clicks along the curve and the tool returns calibrated *x, y* coordinates. Engauge Digitizer [11] offers an exception—its smooth curve mode connects the user’s clicks with an interpolating cubic spline—but its control points are not exposed for editing and there is no image-based fitting; improving the fit requires placing additional digitized points. For tools that return only discrete points, piecewise-linear interpolation can introduce substantial shape error for smooth biological data, and the error introduced depends on the density of manually placed points. Achieving better accuracy requires placing more points.

**ddigitize** takes a different approach. First, the Catmull–Rom initialization produces a smooth curve through sparse anchors without requiring dense point placement.

Second, the automatic image-fitting step adjusts the inner Bézier control points so that the curve is pulled toward the underlying pixel trace—reducing the initial approximation error without additional user effort (in our benchmark, in five of six conditions). If the automatic fit is imperfect, the user can drag individual Bézier handles to correct specific segments. With a few well-placed anchor points, a cubic Bézier chain can therefore represent a complex multi-phase biological trace with high fidelity, and remaining errors can be fixed locally rather than by re-placing all anchor points. In our benchmark, this manual step mattered: without it, the smooth mode was not consistently more accurate than a polyline with nearly twice as many points, whereas with adjusted handles it was more accurate in every condition. We note that Bézier curves can themselves overshoot at sparse or unevenly spaced anchors (see Methods), so the user may occasionally need to adjust handles to prevent fold-back artifacts.

The tool is particularly valuable for electrophysiology, pharmacology, and kinetics, where traces exhibit features (exponential decays, sigmoid activation curves, plateau phases) that are poorly approximated by piecewise-linear extraction. Traces with very sharp, narrow spikes may require additional anchors near the peak to capture the full spike amplitude, since a smooth Bézier interpolant between widely spaced anchors will typically underestimate narrow extrema. For step functions and other piecewise-linear data, the Straight Lines mode, which connects anchors with straight segments, is more appropriate than a smooth curve (S1 File). **ddigitize** is designed for raster images, such as screenshots or scanned figures. When a figure is available in a vector format, the plotted path can often be read directly from the file; such paths are themselves polylines at a fine scale, so the advantage of a smooth representation applies mainly to raster images, where the underlying coordinates are not accessible.

### Design Decisions and Trade-offs

#### Web-based implementation

The decision to implement the tool as a browser application sacrifices some performance compared to native applications but gains high portability, cross-platform compatibility, and local data privacy (no server uploads).

#### Bézier curves over splines

Cubic Bézier curves provide intuitive manual control through visible handle points, whereas spline-based approaches offer less transparent control. For scientific users, understanding and adjusting the curve representation is important.

#### Dual export formats

**ddigitize** exports in both JSON and CSV. JSON preserves the full mathematical representation (Bézier control points, coordinate system metadata, and curve colors), enabling exact curve reconstruction and further analysis. CSV provides a flat table of sampled (*x, y*) coordinates suitable for direct import into Python (pandas, matplotlib), R (ggplot2), Excel, or any analysis environment without additional parsing.

### Limitations and Future Directions

**ddigitize** is deliberately designed around a human-in-the-loop workflow: curve identity is established by the user rather than inferred from image features, which is what gives it an advantage over automated methods on densely overlapping traces. A natural extension would be to add automated suggestions for curve locations as an optional starting point, allowing the user to accept, adjust, or discard them. Multi-panel figures currently require extraction panel by panel, which could be streamlined with a panel-splitting interface in a future version. The tool targets 2D Cartesian plots with linear or logarithmic axes; polar coordinates could be supported with additional calibration modes. The open-source nature of the project invites community contributions for these and other features.

## Conclusions

**ddigitize** provides the scientific community with a freely available, user-friendly tool for extracting numerical data from published graphs and plots. By combining manual control with automated image fitting, the tool supports high-fidelity extraction while minimizing user effort. The browser-based implementation ensures accessibility without installation barriers, while the open-source license encourages community development and verification.

The tool is particularly effective for complex biological traces where existing automated methods struggle. Features like preservation of manual adjustments during editing, multi-curve support, and real-time coordinate calibration make it practical for real-world research workflows.

We invite the community to use, evaluate, and contribute to **ddigitize**, and hope it facilitates data recovery and reanalysis across scientific disciplines.

## Supporting information

S1 File: user manual

demo

## Supporting information

The complete source code for **ddigitize**, including the HTML frontend and JavaScript modules, is freely available at https://github.com/MBGM-lab/ddigitize and https://gitlab.ebrains.eu/lindroosrobert/ddigitize. The application can be launched directly at https://mbgm-lab.github.io/ddigitize/. A citable archive is deposited at https://doi.org/10.5281/zenodo.22687235.

**S1 File. User manual**. Detailed instructions for using all features of **ddigitize**.

**S1 Video. Tutorial screencast**. Video demonstration of typical digitization workflow.

**S2 File. LineFormer tracing results**. Annotated figures showing LineFormer tracings for all 45 synthetic test plots (three visual styles × five curve counts × three overlap conditions). Each figure is shown as a 2×2 block: top row shows the original color image with LineFormer tracings in black; bottom row shows the BW dashed and BW solid originals with LineFormer tracings in color. Tracing color is chosen to maximize contrast with the underlying image.

**S1 Fig. Original example figures**. The five synthetic color figures as they were traced with **ddigitize**, LineFormer and WebPlotDigitizer for the tracing comparisons in Figs 4–6: **(a)** dose-response curves (Eq (9)), **(b)** action potentials (Eq (10)), **(c)** Na^+^ currents (Eq (11)), **(d)** calcium imaging (Eq (12)) and **(e)** local field potentials (Eq (13)), with the parameters in S1 Table. Each figure is shown on its own page. Panels b–e are the two panels each of the electrophysiology and time-series figures, cropped and traced separately by all three tools. The images, **ddigitize** sessions and WebPlotDigitizer projects are in the `example_figures` folder of the code repository.

**S2 Fig. Mean MAE on the 12-curve benchmark figures**. As Fig 9, for the 12-curve figures of the three curve families (BW solid style), traced with five points per curve. Each cell shows the mean absolute error (percentage of y-range) for one tool (rows) and overlap condition (columns), averaged over the 12 curves; every tool traced all 12 curves in each figure. The color scale is the same as in Fig 9.

**S1 Table. Parameters of the synthetic example figures**. Per-trace parameters of the generating functions of the example figures (Eqs (9)–(13)); parameters shared by all traces of a panel are given in the Methods.

## Acknowledgments

We thank beta testers and collaborators for valuable feedback during software development. We thank the developers of WebPlotDigitizer for inspiration and for making their tool freely available to the community. We also thank the two anonymous reviewers for their valuable feedback, which improved the manuscript.

## References

1. de Casteljau P. Outillage, Méthodes de Calcul. Paris, France: André Citroën Automobiles S.A.; 1959. INPI Enveloppe Soleau No. 40.040.

2. Bézier P. Numerical Control: Mathematics and Applications. New York, NY: John Wiley & Sons; 1972.

3. Forrest AR. Interactive interpolation and approximation by Bézier polynomials. The Computer Journal. 1972;15(1):71–9. doi:10.1093/comjnl/15.1.71.

4. Gordon WJ, Riesenfeld RF. Bernstein-Bézier Methods for the Computer-Aided Design of Free-Form Curves and Surfaces. Journal of the ACM. 1974 Apr;21(2):293–310. doi:10.1145/321812.321824.

5. Schneider PJ. An algorithm for automatically fitting digitized curves. In: Glassner AS, editor. Graphics Gems. Boston: Academic Press; 1990. p. 612–26.

6. Pick JL, Nakagawa S, Noble DWA. Reproducible, flexible and high-throughput data extraction from primary literature: The metaDigitise R package. Methods Ecol Evol. 2019;10(3):426–31. doi:10.1111/2041-210X.13118.

7. Rohatgi A. WebPlotDigitizer: Version 5.2 [Internet]; 2024 [cited 2026]. Available from: https://automeris.io/WebPlotDigitizer.

8. Drevon D, Fursa SR, Malcolm AL. Intercoder reliability and validity of WebPlotDigitizer in extracting graphed data. Behav Modif. 2017;41(2):323–39. doi:10.1177/0145445516673998.

9. PlotDigitizer. PlotDigitizer: Version 3.1.6; 2026. Available from: https://plotdigitizer.com.

10. Tummers B. DataThief III; 2006. Software; retired 2025. https://datathief.org.

11. Mitchell M, Muftakhidinov B, Winchen T, Wilms A, van Schaik B, badshah400, et al. markummitchell/engauge-digitizer: Nonrelease. Zenodo; 2020. Version v12.2.1. doi:10.5281/zenodo.3941227.

12. Masry A, Long DX, Tan JQ, Joty S, Hoque E. ChartQA: A Benchmark for Question Answering about Charts with Visual and Logical Reasoning. In: Findings of the Association for Computational Linguistics: ACL 2022. Association for Computational Linguistics; 2022. p. 2263–79. doi:10.18653/v1/2022.findings-acl.177.

13. Shivasankaran VP, Hassan MY, Singh M. LineEX: Data Extraction from Scientific Line Charts. In: 2023 IEEE/CVF Winter Conference on Applications of Computer Vision (WACV); 2023. p. 6202–10. doi:10.1109/WACV56688.2023.00615.

14. Lal J, Mitkari A, Bhosale M, Doermann D. LineFormer: Line Chart Data Extraction Using Instance Segmentation. In: Fink GA, Jain R, Kise K, Zanibbi R, editors. Document Analysis and Recognition -ICDAR 2023. Cham: Springer Nature Switzerland; 2023. p. 387–400. doi:10.1007/978-3-031-41734-4 24.

15. Yang W, He J, Li Q. ChartLine: Automatic Detection and Tracing of Curves in Scientific Line Charts Using Spatial-Sequence Feature Pyramid Network. Sensors. 2024;24(21):7015. doi:10.3390/s24217015.

16. Catmull E, Rom R. A class of local interpolating splines. In: Barnhill RE, Riesenfeld RF, editors. Computer Aided Geometric Design. Academic Press; 1974. p. 317–26. doi:10.1016/B978-0-12-079050-0.50020-5.

17. Sarfraz M, Masood A. Capturing outlines of planar images using Bézier cubics. Comput Graph. 2007;31(5):719–29. doi:10.1016/j.cag.2007.05.002.

18. Bovet J. GraphClick, version 3.1.1; 2026. Arizona Software; macOS desktop plot digitizer, open-source release. https://github.com/jean-bovet/GraphClick.

