## Supplementary material for "ddigitize: An Interactive Web-Based Tool for Extracting Data from Scientific Plots": S1 File: user manual

### ddigitize: User Manual

Supporting Information S1 File

Technical reference for all features

---

#### Contents

| | | |
|---|---|---|
| **1** | **Overview** | **2** |
| **2** | **Keyboard Shortcut Summary** | **2** |
| **3** | **Tips and Best Practices** | **3** |
| **4** | **Image Loading** | **3** |
| **5** | **Canvas Navigation** | **4** |
| **6** | **Coordinate System Calibration** | **4** |
| 6.1 | Standard calibration (two points per axis) | 4 |
| 6.2 | Scale-bar / origin mode | 4 |
| 6.3 | Logarithmic axes | 5 |
| 6.4 | Tilted axes | 5 |
| 6.5 | Axis display options | 5 |
| 6.6 | Clearing the calibration | 5 |
| **7** | **Paths** | **5** |
| 7.1 | Creating paths | 5 |
| 7.2 | Selecting the active path | 5 |
| 7.3 | Renaming a path | 6 |
| 7.4 | Path color | 6 |
| 7.5 | Duplicating a path | 6 |
| 7.6 | Deleting a path | 6 |
| 7.7 | Remove All | 6 |
| 7.8 | Path visibility in the list | 6 |
| **8** | **Placing Anchor Points** | **6** |
| 8.1 | Removing a point | 6 |
| 8.2 | Inserting a point on an existing curve | 6 |
| **9** | **Curve Fitting** | **7** |
| 9.1 | Smooth Curves (Bézier) | 7 |
| 9.2 | Straight Lines | 7 |
| 9.3 | Automatic image fitting | 7 |
| **10** | **Editing Control Handles** | **7** |
| 10.1 | Dragging handles and anchors | 7 |
| 10.2 | Symmetric handles | 7 |
| 10.3 | Lock handles | 8 |
| **11** | **Extending a Path** | **8** |
| **12** | **Precision Placement** | **8** |
| 12.1 | Precision cursor mode | 8 |
| 12.2 | Arrow-key nudge | 8 |
| 12.3 | Slow handle drag | 8 |
| **13** | **Undo and Redo** | **8** |
| **14** | **Data Export** | **9** |

### 1 Overview

*ddigitize* is a browser-based tool for extracting numerical data from scientific images. Users place a small number of anchor points along a curve of interest; the tool fits a smooth, $C^1$-continuous cubic Bézier chain through those points and optionally refines it to hug the underlying image trace.

No installation is required. The application runs entirely in the browser and stores no data on any server. The interface consists of a full-window canvas on the left and a collapsible sidebar on the right, with a toolbar across the top.

The general workflow is:

1. Load an image (or load a previously saved session — see Section 15 — to resume earlier work).
2. Define the coordinate system (optional but recommended).
3. Place anchor points along each curve of interest.
4. Choose a fitting mode and click **Smooth Curves** or **Straight Lines**.
5. Fine-tune control handles manually if needed.
6. Export the digitized data as JSON or CSV.

### 2 Keyboard Shortcut Summary

| Shortcut | Action |
| --- | --- |
| Left-click (canvas) | Place anchor point |
| `Alt+Click` (near anchor) | Remove anchor point |
| `Ctrl+drag` (on anchor) | Move anchor and both handles together (preserves local curve shape) |
| `Ctrl+Shift+drag` | Translate entire current path (all anchors and handles) |
| `Shift`+drag (on handle/anchor) | Slow drag to one-fifth speed |
| `Ctrl+Click` (near curve) | Insert anchor point on segment |
| Right-click on anchor | Toggle symmetric handles on/off |
| `Tab` (hover near CPs) | Cycle highlight ring through overlapping control points |
| `f` | Toggle precision cursor mode (crosshair at 0.2× mouse speed) |
| `Enter` (precision mode) | Place point at precision crosshair |
| Arrow keys | Nudge last point / crosshair by 1 image px |
| `Shift`+Arrow | Nudge by 10 image px |
| `Ctrl+Shift`+Arrow | Nudge by 0.1 image px |
| `Shift`+left-drag | Zoom rectangle |
| Right-click drag | Pan canvas |
| Scroll wheel | Zoom in/out |
| `Ctrl+0` | Fit image to window |
| `Ctrl+Z` | Undo |
| `Ctrl+Y` / `Ctrl+Shift+Z` | Redo |
| `Ctrl+V` | Paste image from clipboard |

On macOS, substitute `Cmd` for `Ctrl` throughout.

### 3 Tips and Best Practices

- **Calibrate before placing points.** The live coordinate readout in the canvas corner lets you verify placement accuracy in real units as you click.
- **Fewer, well-placed points beat a dense grid.** Four to six anchors at salient features (peak, inflection, asymptote, endpoint) give better results than twenty evenly-spaced clicks along a flat region.
- **Zoom in for precision.** Use Shift+drag to zoom into a region before placing anchors near closely spaced features. Press `Ctrl+0` to return to the full overview.
- **Use precision cursor mode for fine-detail placement.** Press `f` to activate the crosshair cursor, which tracks at one-fifth mouse speed. Combine with arrow-key nudging (`Ctrl+Shift`+Arrow for 0.1 px steps) for sub-pixel accuracy without requiring a high-DPI display.
- **Use Ctrl+Click to add detail locally.** If the automatic fit misses a feature, `Ctrl+Click` on the problematic segment to insert a point there, then drag it to the correct position. Existing segments are unaffected.
- **Light-on-dark traces.** The image-fitting algorithm targets dark pixels. For curves that are lighter than their background, invert the image in an external editor before loading.
- **Multiple curves on one figure.** Use **New Path** for each trace. Assign meaningful names by double-clicking the path name. All paths are exported together in a single JSON or CSV file, with each trace identified by its name and color.
- **Digitizing families of curves.** If several curves in a figure share a similar shape (e.g. voltage-clamp step responses at different holding potentials), fit the first curve precisely, then click □□ to duplicate it. Select the copy and drag its handles or anchor points to match the next curve, reusing the overall shape while adjusting local features. This is faster than placing anchor points from scratch for each trace.
- **JSON preserves the full Bézier representation.** Use JSON export if you need exact curve reconstruction or session resumption. Use CSV for direct import into plotting or statistics software.
- **Relative origin for bar charts.** When digitizing bar or column charts, enable **Relative origin** or set the coordinate origin to the bar baseline using **Set Origin** in the calibration panel; the exported heights will then be measured from zero automatically.
- **Save your work regularly.** The browser holds all state in memory; closing the tab or refreshing the page will erase the current session. Click **JSON** after each fitting step to keep a recoverable snapshot. Use **Load session** with the same image to resume exactly where you left off. For a different crop or scan of the figure, see Section 15.
- **Collaborate by sharing the JSON.** Because the session file is plain JSON, a collaborator can load it (with the original image) to inspect, extend, or correct the traced curves and re-export.

### 4 Image Loading

An image can be loaded by any of three methods:

1. **File picker.** Click **Choose file** in the toolbar (or the large drop zone shown when no image is loaded). Accepts PNG, JPEG, BMP, GIF, and WebP.
2. **Drag-and-drop.** Drag any image file from your file manager and drop it onto the canvas or the welcome drop zone.
3. **Clipboard paste.** Press `Ctrl+V` (or `Cmd+V` on macOS) to paste an image copied from another application or a web browser (e.g. right-click → Copy image on a figure in a PDF viewer or web page).

Loading a new image resets all paths but preserves the current coordinate system calibration. The image fills the canvas and can be shown or hidden at any time using the **Hide Image** / **Show Image** toggle button in the toolbar without affecting paths or calibration.

**Example figure.** To try the full workflow without your own data, click **Load example** in the toolbar (or the *Load an example figure* link in the welcome drop zone). This opens a synthetic dose-response figure together with a saved session: both axes are already calibrated (logarithmic $x$-axis) and the four curves, A–D, are traced. You can then edit anchors and handles, add paths, and export to JSON or CSV. If paths have already been traced, you are asked before they are replaced.

### 5 Canvas Navigation

| Action | Behavior |
| --- | --- |
| Scroll wheel | Zoom in/out centered on the canvas center |
| Right-click drag | Pan the canvas freely |
| `Shift`+left-drag | Draw a zoom rectangle; release to zoom into that region |
| `Ctrl+0` | Fit the entire image to the window (`Cmd+0` on macOS) |

The current zoom level is shown as a percentage in the toolbar (maximum 4000 %). Zoom and pan state are not affected by undo/redo. Use `Ctrl+0` to quickly return to a full overview after zooming in for fine adjustments.

A live coordinate readout displays the cursor position in calibrated real-world units (or in pixels if no calibration has been defined) whenever the pointer is over the canvas.

### 6 Coordinate System Calibration

Calibration maps pixel positions on the canvas to physical units and is optional; without it, exported coordinates are in raw image pixels.

Click **Coordinate System** in the toolbar to open the calibration panel. The panel can remain open while you work; clicking elsewhere on the canvas while the panel is open does *not* place anchor points. Opening or closing the panel re-fits the image to the canvas (as **Fit**). Axes are saved automatically; close the panel with **Close** when finished.

#### 6.1 Standard calibration (two points per axis)

1. Opening the panel starts with the X axis (the **X-axis** button is highlighted green while that axis is active). Enter the real-world X values in the **P1** and **P2** fields.
2. Click two points of known X value on the image (e.g. two labeled tick marks). The points are shown as colored circles joined by an overlay line. As soon as the second point is placed, the X axis is saved and the panel moves on to the Y axis.
3. Repeat for the Y axis, then click **Close**.

The points can also be placed first and the values typed afterwards: an axis is saved as soon as it has two points and valid values. If the values are invalid (missing, equal, or $\leq 0$ on a logarithmic axis), the status line in the panel explains why and the axis is not saved.

To adjust an axis later, click **X-axis** or **Y-axis**. Its two points become draggable again, and dragging them or editing **P1**/**P2** updates the saved axis immediately. Values can be edited at any time while the panel is open, even when the other axis is active.

#### 6.2 Scale-bar / origin mode

If the natural axis intersection is not visible or inconvenient to click (e.g. bar charts, figures with the origin outside the plot area), use the origin mode:

1. Calibrate X and Y axes as above, but use any two convenient reference marks on each axis — their pixel span sets the scale factor (value span ÷ pixel length); their absolute positions do not matter.

2. Enter the real-world value of your reference point in the **X** and **Y** fields next to **Set Origin** (default (0, 0); for example $-85$ and 0).

3. Click **Set Origin** and click that point on the image.

The values can also be changed after the point is placed; the calibration updates immediately. On a logarithmic axis the origin is not used.

When an origin is set, exported coordinates are computed as $X_{\text{origin}} + (x_{\text{pixel}} - x_{\text{origin}}) \times \text{scale}_x$ and $Y_{\text{origin}} - (y_{\text{pixel}} - y_{\text{origin}}) \times \text{scale}_y$, where $(X_{\text{origin}}, Y_{\text{origin}})$ are the values you entered (pixel $y$ runs downwards). The origin crosshair can be repositioned by dragging it while the calibration panel is open.

#### 6.3 Logarithmic axes

Check **Log X** or **Log Y** in the calibration panel to apply logarithmic interpolation between the two reference values on that axis. Both reference values must be strictly positive. Log mode is compatible with all other calibration options.

#### 6.4 Tilted axes

By default, *ddigitize* uses only the horizontal pixel component for X and the vertical pixel component for Y (axis-aligned mode). If the image axes are rotated relative to the screen, check **Tilted axes** to switch to full vector projection: the pixel coordinate is projected onto the actual direction vector of each calibration line. Because each axis is projected separately, the two axes must be perpendicular to each other; skewed (non-perpendicular) axes are not supported.

#### 6.5 Axis display options

In the calibration panel:

- **Axis color pickers** — change the overlay line color for the X axis (default red) and Y axis (default green) independently.

- **Axis line width** — adjusts the thickness of the overlay lines (0.5–10 px, default 2 px).

#### 6.6 Clearing the calibration

Click **Clear Axes** in the toolbar (visible only when a calibration is set) to remove the coordinate system and revert to pixel coordinates. A confirmation dialog is shown. Alternatively, **Reset to Default** inside the calibration panel performs the same action.

### 7 Paths

Each extracted curve is stored as a *path*. Multiple independent paths can coexist in one session. Paths are listed in the sidebar under **Paths**; the active path is highlighted in blue.

#### 7.1 Creating paths

Click **New Path** in the toolbar to add a new empty path. New paths are assigned colors automatically from a 10-color palette; colors cycle if more than ten paths exist. A single red Path 1 is created automatically on startup or when the last path is deleted.

#### 7.2 Selecting the active path

Click any path name in the sidebar list. The active path is drawn on top of all other paths, so its anchors and handles stay visible. Only the active path receives new anchor point clicks; its control handles are shown on the canvas.

##### 7.3 Renaming a path

Double-click the path name in the sidebar. An inline text field appears; press `Enter` or click away to confirm, `Esc` to cancel.

##### 7.4 Path color

The color swatch / picker in the **Active Path** card of the sidebar sets the color of the current path. The path list and canvas update instantly.

##### 7.5 Duplicating a path

Click the ⎕⎕ button on any path list item to create an identical copy of that path. The duplicate is inserted directly below the original in the list, inherits all anchor points, Bézier segments, and color, and is named *Path N* where $N$ is the total number of paths after insertion. The duplicate becomes the active path immediately, so it can be renamed, recolored, or independently adjusted without affecting the original. Duplication is fully undoable with `Ctrl+Z`.

A typical use case is digitizing a family of related curves: fit one curve, duplicate it, select the duplicate, and drag its handles or anchor points to match the next curve in the figure — reusing the overall shape while adjusting local features.

##### 7.6 Deleting a path

Click the $\times$ button on any path list item. A confirmation dialog is shown. Deleting the last remaining path automatically creates a new empty Path 1.

##### 7.7 Remove All

Click **Remove All** at the right end of the toolbar to delete every path and start over. The background image and coordinate calibration are preserved. A confirmation dialog is shown before proceeding.

##### 7.8 Path visibility in the list

Each path item shows a color swatch, the path name, the per-path relative origin toggle ($\odot$), the extend button ($+$), the duplicate button (⎕⎕), and the delete button ($\times$). Paths are always rendered on the canvas; there is no per-path hide toggle, but the entire background image can be hidden with **Hide Image** to inspect curves in isolation.

#### 8 Placing Anchor Points

With an image loaded and the calibration panel closed, left-click anywhere on the canvas to place an anchor point on the active path. Points are shown as filled circles. At least two points are required before curve fitting.

##### 8.1 Removing a point

`Alt+Click` near any existing anchor point removes it. If the path has already been fitted, the segments touching that point are removed; all other segments are preserved unchanged.

##### 8.2 Inserting a point on an existing curve

`Ctrl+Click` near any fitted segment inserts a new anchor point at that location. Only the segment containing the click is split into two; all other segments and their manually adjusted handles are unchanged. This is the recommended way to add detail to a specific region without re-fitting the whole path.

### 9 Curve Fitting

#### 9.1 Smooth Curves (Bézier)

Click **Smooth Curves** in the toolbar after placing at least two anchor points. The tool:

1. Computes initial Bézier control points from a Catmull-Rom-inspired formula, ensuring $C^1$-continuous (kink-free) transitions at every anchor.

2. Automatically runs image fitting (see Section 9.3) to snap the curve to the underlying trace in the image.

Interior anchor points are assigned symmetric handles by default; the two handles at each interior anchor are mirror images, maintaining smoothness. See Section 10 for how to adjust handles manually.

#### 9.2 Straight Lines

Click **Straight Lines** to connect anchor points with straight segments. No image fitting is applied. This mode is suitable for step functions, piecewise-linear data, or cases where curve smoothing is not desired.

#### 9.3 Automatic image fitting

After initial Bézier generation, *ddigitize* automatically refines the curve to match the underlying image trace by gradient descent on the inner control points of each segment, pulling them toward nearby pixels that match the detected curve color.

Automatic image fitting is triggered every time **Smooth Curves** is clicked. It can only improve — not degrade — accuracy: the result is accepted only when it reduces or maintains the fitting error relative to the initial Bézier chain.

### 10 Editing Control Handles

After fitting, the Bézier control handles (shown as smaller colored circles connected to the anchors by lever lines) are visible for the active path. Anchors are shown as larger filled circles.

#### 10.1 Dragging handles and anchors

Click and drag any control handle to adjust the local curve shape. Dragging an anchor point repositions it while leaving its handles fixed in space, allowing the incoming and outgoing curve directions to be changed independently.

To move an anchor together with both of its handles as a rigid group — preserving the local curve shape at that anchor — hold `Ctrl` while dragging the anchor (`Ctrl+drag`). This is useful for repositioning a feature of the curve (e.g. a peak or inflection point) without altering its shape.

To translate the *entire* path without changing its shape, hold `Ctrl+Shift` and drag anywhere on the canvas (`Ctrl+Shift+drag`). All anchor points and control handles move by the same offset. This is convenient for aligning a path that was traced on an image that has since been replaced or re-cropped.

When anchor points or handles lie very close together, hovering the mouse over them highlights the nearest one with a gold ring. If several overlap, press `Tab` to cycle through them; the ring moves to each candidate in turn. Clicking or dragging while the ring is visible acts on the highlighted control point rather than whichever happens to be topmost.

#### 10.2 Symmetric handles

By default, interior anchors have *symmetric* handles: moving one handle automatically mirrors the opposite handle's direction, keeping the curve smooth ($C^1$) at that anchor. Right-click an anchor to toggle its symmetry off, allowing the two handles to move independently (useful for cusps or sharp changes in direction). Right-click again to restore symmetry. Anchors with symmetric handles are marked with an **S** on the canvas.

To create a *corner* anchor, press `c` directly after placing the point, while the path is still being drawn; press `c` again to undo it.

#### 10.3 Lock handles

Check **Lock handles** in the **Active Path** card of the sidebar to enforce equal handle lengths in addition to equal directions: both handles on a symmetric anchor become exact mirror images. Uncheck to allow different handle lengths (the default, where only direction is mirrored).

### 11 Extending a Path

To append more anchor points to an already-fitted path without discarding existing segments:

1. Click the **+** button next to the path name in the sidebar. The button label changes to **Extending...** and turns orange.
2. Click new anchor points on the canvas. They are added after the last existing point.
3. Click **Smooth Curves** or **Straight Lines** to fit the new portion. Only the extension is re-fitted; all existing segments and any manually adjusted handles are preserved exactly.
4. Clicking the **Extending...** button again cancels extend mode without fitting.

### 12 Precision Placement

Two complementary tools help when placing points or adjusting handles in high-density or fine-detail regions.

#### 12.1 Precision cursor mode

Press `f` to toggle *precision cursor mode*. A red crosshair appears on the canvas and moves at one-fifth the speed of the mouse, allowing sub-pixel accuracy. While the mode is active:

- **Left-click** or `Enter` places a new anchor point at the crosshair position.
- **Arrow keys** nudge the crosshair in image pixel space (see below).
- Press `f` again (or `Escape`) to exit.

#### 12.2 Arrow-key nudge

Arrow keys move the last placed anchor point (or the precision crosshair when precision cursor mode is active) in image pixel coordinates:

| Keys | Step size |
| --- | --- |
| Arrow | 1 image pixel |
| `Shift`+Arrow | 10 image pixels |
| `Ctrl+Shift`+Arrow | 0.1 image pixel (sub-pixel fine adjustment) |

Arrow-key nudge also works when extending an existing path.

#### 12.3 Slow handle drag

Hold `Shift` while dragging a control point or handle to reduce mouse movement to one-fifth speed. The modifier can be pressed or released at any point during the drag without the handle jumping.

### 13 Undo and Redo

| | |
| --- | --- |
| `Ctrl+Z` (or `Cmd+Z`) | Undo last action |
| `Ctrl+Y` or `Ctrl+Shift+Z` (or `Cmd+Y` / `Cmd+Shift+Z`) | Redo |

Up to 50 undo steps are retained. Every point placement, curve fit, handle drag, point insertion, point removal, path duplication, and calibration action is individually undoable. Undo/redo operates per path using stored snapshots; switching the active path does not clear the history.

### 14 Data Export

#### 14.1 Filename

The base filename for exported files is set in the **filename** text field in the toolbar (default: `curves`). The appropriate extension (`.json` or `.csv`) is appended automatically.

#### 14.2 JSON export

Click **JSON** to download a JSON file containing all paths. The top-level object has two keys:

```
{
  "coordinate_system": { ... },
  "curves": [ ... ]
}
```

Each element of `curves` is one path object. The keys present depend on the path type.

**Smooth path** (`line_type: "smooth"`):

```
{
  "name":           "Path 1",
  "color":          "#ff0000",
  "line_type":      "smooth",
  "num_points":     5,
  "xy_values":      { "x": [...], "y": [...] },
  "bezier_path":    "M x y C b1x b1y b2x b2y ex ey ...",
  "pixel_points":   [ { "x":..., "y":..., "corner": false,
                        "symmetric": true,
                        "handleIn": null, "handleOut": null }, ... ],
  "pixel_segments": [ [P0, B1, B2, P3], ... ]
}
```

**Straight-line or unprocessed path**:

```
{
  "name":        "Path 3",
  "color":       "#00aa00",
  "line_type":   "straight",   // or "none" if unprocessed
  "num_points":  4,
  "xy_values":   { "x": [...], "y": [...] },
  "pixel_points": [ { "x":..., "y":... }, ... ]
}
```

**Key descriptions:**

- **coordinate_system**: calibration points, reference values, and flags (log scale, tilted axes), and the origin with its real-world value (`vx`, `vy`), if set.
- **name**, **color**, **line_type**, **num_points**: path metadata. `line_type` is `"smooth"`, `"straight"`, or `"none"` (unprocessed).
- **xy_values**: sampled ($x$, $y$) in calibrated units (or raw image pixels if no calibration is set). Smooth paths: 50 samples per Bézier segment. Straight and unprocessed paths: one entry per anchor.
- **bezier_path**: SVG cubic Bézier path string in calibrated real-unit space (`M x y C b1x b1y b2x b2y ex ey ...`). Present only for smooth paths. Encodes the fitted control points and allows exact curve reconstruction in any SVG-capable tool.

- **pixel_points**: anchor positions in raw image-pixel coordinates. Each entry is an object with at minimum `x` and `y`. Smooth paths also carry: `corner` (boolean — true for corner anchors marked with `c`); `symmetric` (boolean — whether the two handles are mirrored); `handleIn` and `handleOut` (`{"dx":...,"dy":...}` offsets from the anchor, or `null` for non-corner anchors). Used by **Load session** to restore exact anchor placement independent of calibration.

- **pixel_segments**: fitted Bézier control-point array in raw image-pixel coordinates. Each entry is a four-element array `[P0, B1, B2, P3]` where P0/P3 are anchor points and B1/B2 are the inner control handles. Present only for smooth paths. Enables exact session restoration and pixel-space curve reconstruction.

#### 14.3 CSV export

Click **CSV** to download a flat table with columns: `path_id`, `name`, `color`, `model`, `x`, `y`.

One row per sampled point; paths are concatenated in order. The `model` column is reserved and currently left blank.

#### 14.4 Export warnings

If any path has points but has not been fitted (line type `none`), a confirmation dialog warns that those paths will be exported as raw anchor pixel coordinates. If no coordinate system has been calibrated, a separate dialog warns that all coordinates will be in pixels.

#### 14.5 Relative origin

The **Relative origin** checkbox in the toolbar subtracts the first anchor point of each path from all its exported coordinates, so that each trace starts at (0, 0). This is useful when comparing traces that begin at different baseline levels, or when absolute axis position is less important than the shape of the curve.

Individual paths can override the global setting using the ⊙ button in the path list (next to the path name):

- **Gray (default)**: inherits the global checkbox.

- **Blue**: relative origin forced ON for this path regardless of the global setting.

- **Red**: relative origin forced OFF for this path regardless of the global setting.

Click the ⊙ button to cycle between these three states.

### 15 Session Persistence

A JSON file exported from *ddigitize* contains everything needed to fully restore a digitization session: the coordinate system calibration and, for every path, the anchor positions and Bézier control points stored in raw image-pixel coordinates (`pixel_points` and `pixel_segments`). This allows work to be saved and resumed across browser sessions, shared between collaborators, or extended with additional traces at a later date.

#### 15.1 Saving a session

Click **JSON** in the toolbar to download the current session. The exported file serves both as a data file (calibrated $x, y$ values for analysis) and as a session file (pixel-space representation for restoration). No separate “save” step is needed.

#### 15.2 Loading a session

Click **Load session** in the toolbar and select a previously exported JSON file. *ddigitize* will:

1. Restore the coordinate system calibration stored in the file (X and Y axes, log scale flags, origin, tilted-axes mode). Files saved before the tilted-axes setting was stored keep whatever is currently ticked, so tick **Tilted axes** again if you used it.

2. Recreate every path with its name, color, anchor positions, and smooth Bézier curves, all in image-pixel space.

**Important:** restoring saved pixel positions requires the *same image* to be loaded first. The pixel-space coordinates in the JSON are meaningless without the original image; *ddigitize* does not embed image data in the exported file. Load the image as usual before clicking **Load session**. For a different crop or scan, see below.

After loading, all paths and calibration are immediately editable. You can add new paths, insert or remove anchor points, re-run image fitting, and re-export as you would in a fresh session.

#### 15.3 Loading onto a different crop or scan of the figure

If the figure is split across several images (for example a plot clipped in two), or you have a new scan at a different size, the saved pixel positions no longer line up. In that case:

1. Load the new image and calibrate its axes first (**Coordinate System**).
2. Click **Load session** and choose the JSON file.
3. Because the image is already calibrated, *ddigitize* asks how to place the curves. Choose **Map onto current axes**.

Each curve is converted from the saved calibration to real-world values and placed at the matching position on the new image's axes. This corrects for shift, scale, and crop differences, including on logarithmic axes, and the current calibration is kept. Choose **Use saved calibration** to restore the file's calibration and pixel positions instead, or **Cancel** to load nothing. Parts of a curve that fall outside the new image are kept, but lie off-canvas.

If the session was saved without a calibration, there are no real-world values to map from: the curves are placed at their saved pixel positions and the current axes are kept. Select a path and use `Ctrl+Shift`+drag to move it into place.
