## Supplementary material for "ddigitize: An Interactive Web-Based Tool for Extracting Data from Scientific Plots": S1 Fig

**a** Dose-response curves



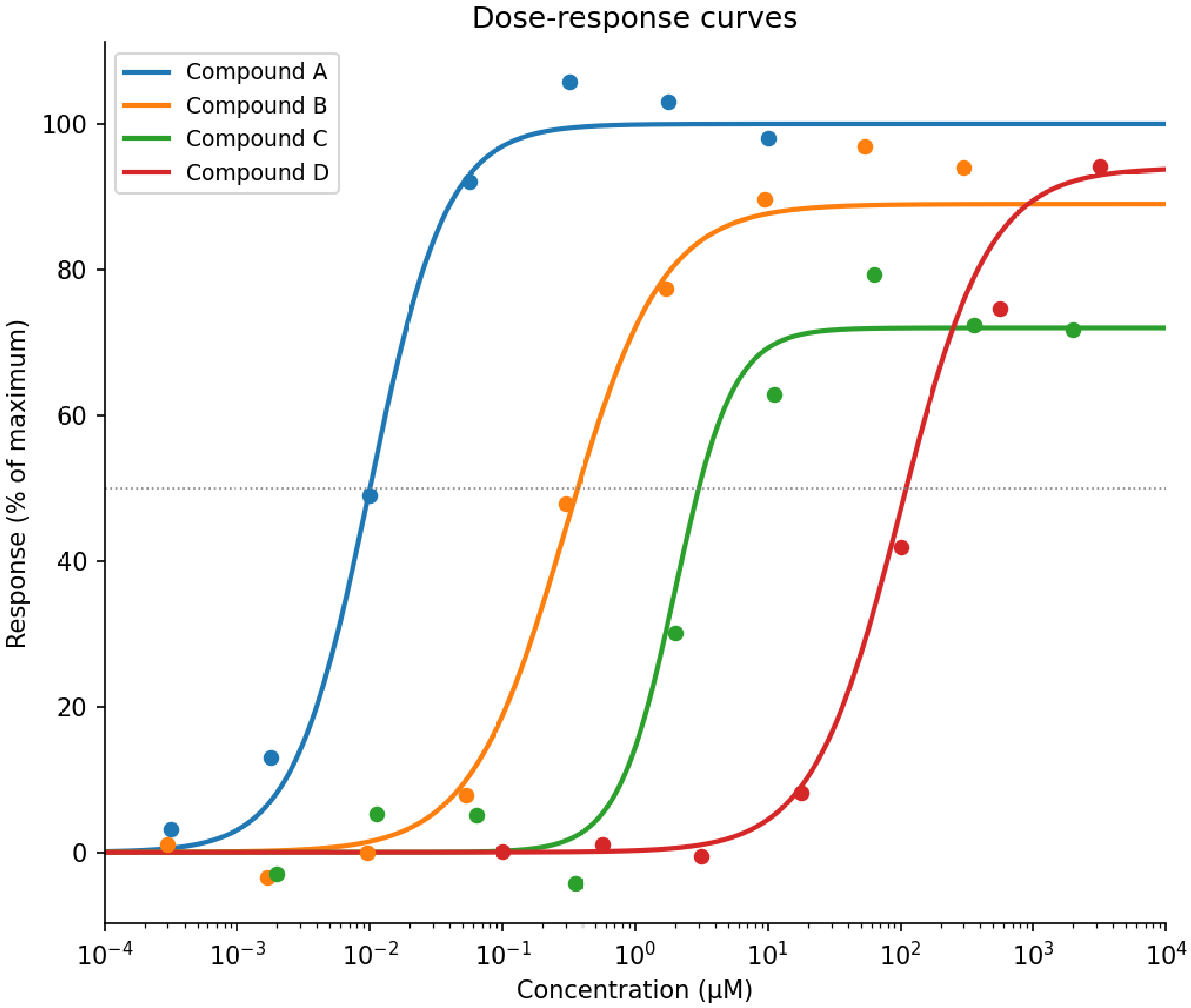

**b** Action potentials

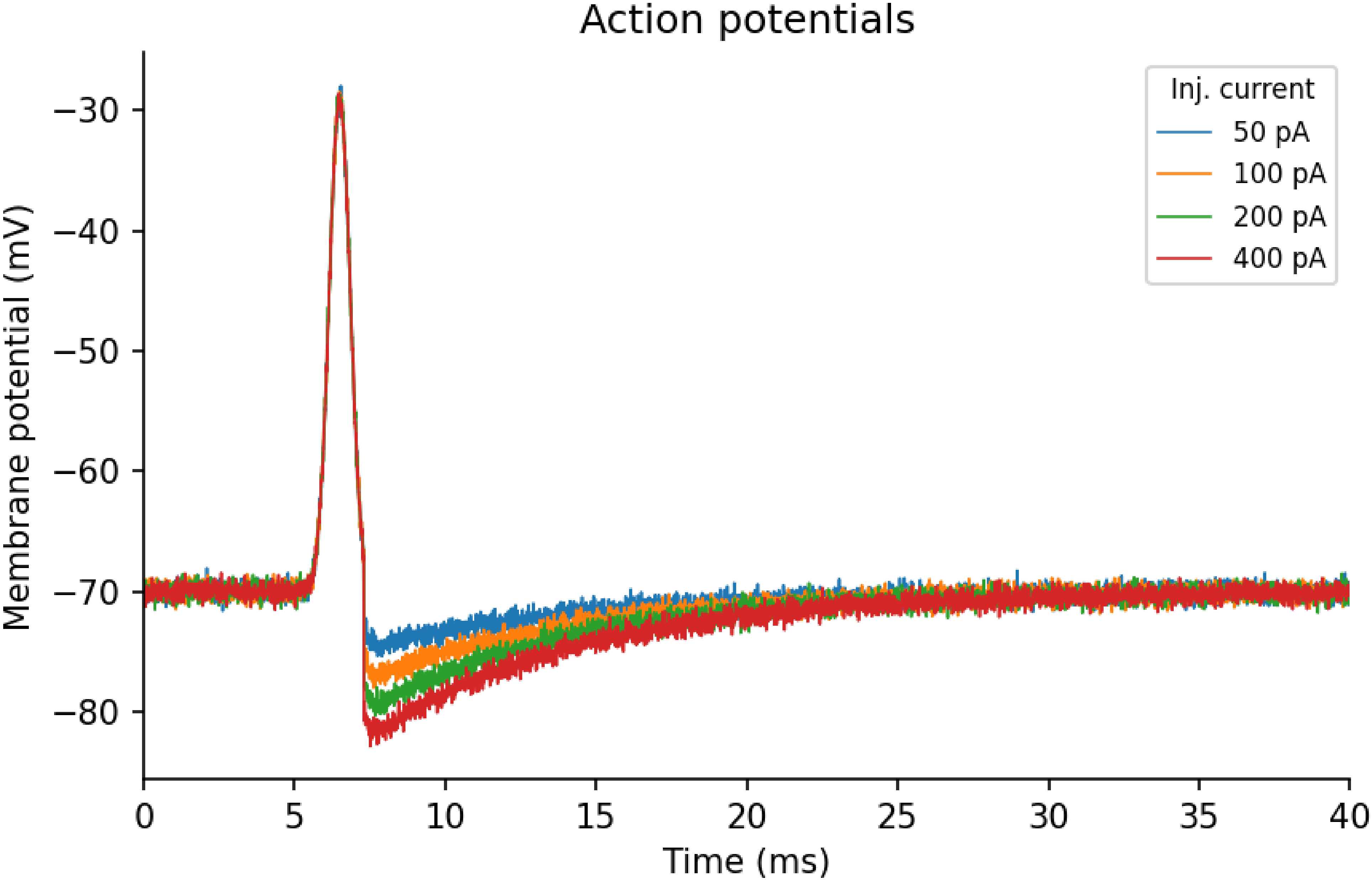

**c** $Na^+$ currents

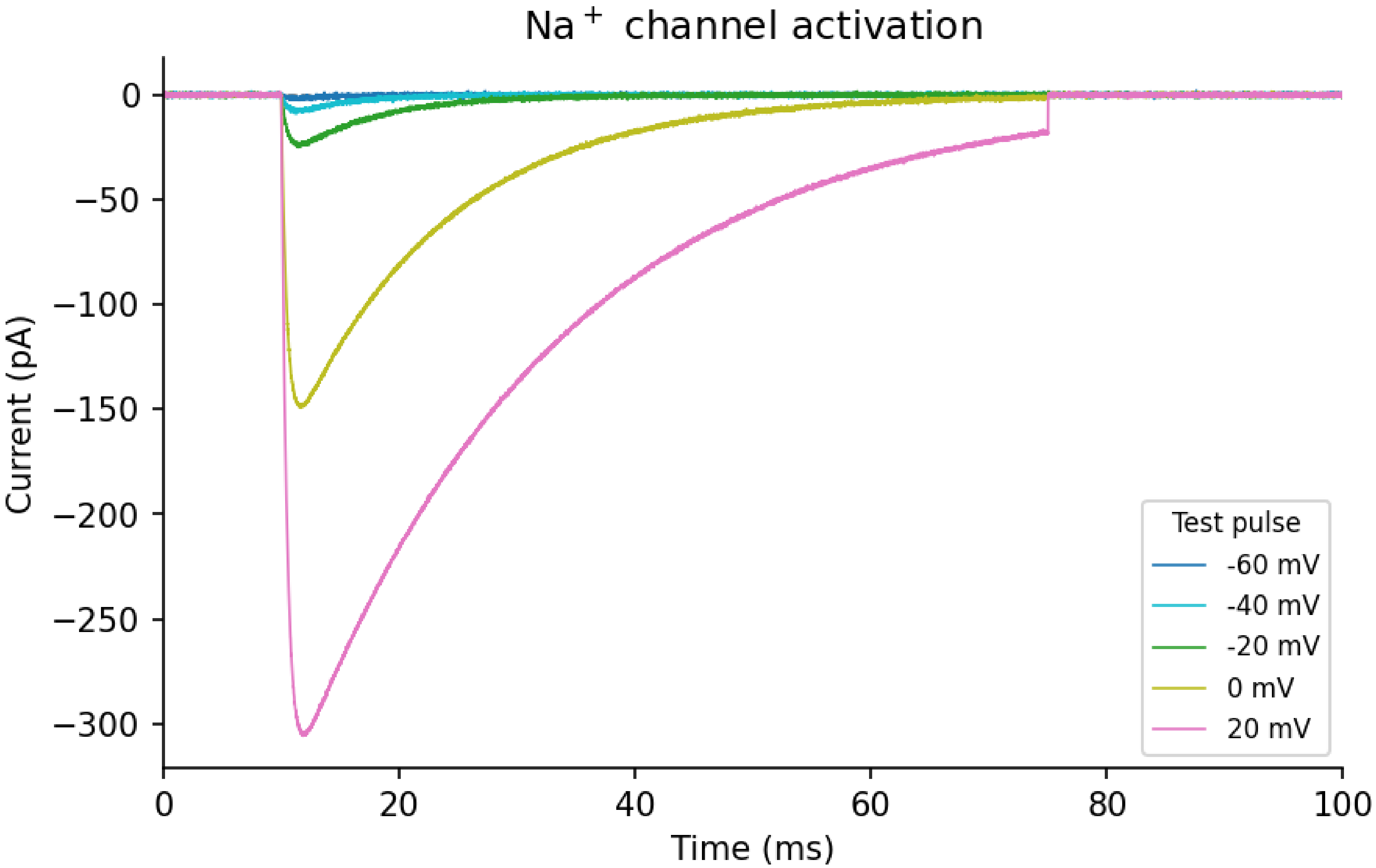

**d** Calcium imaging

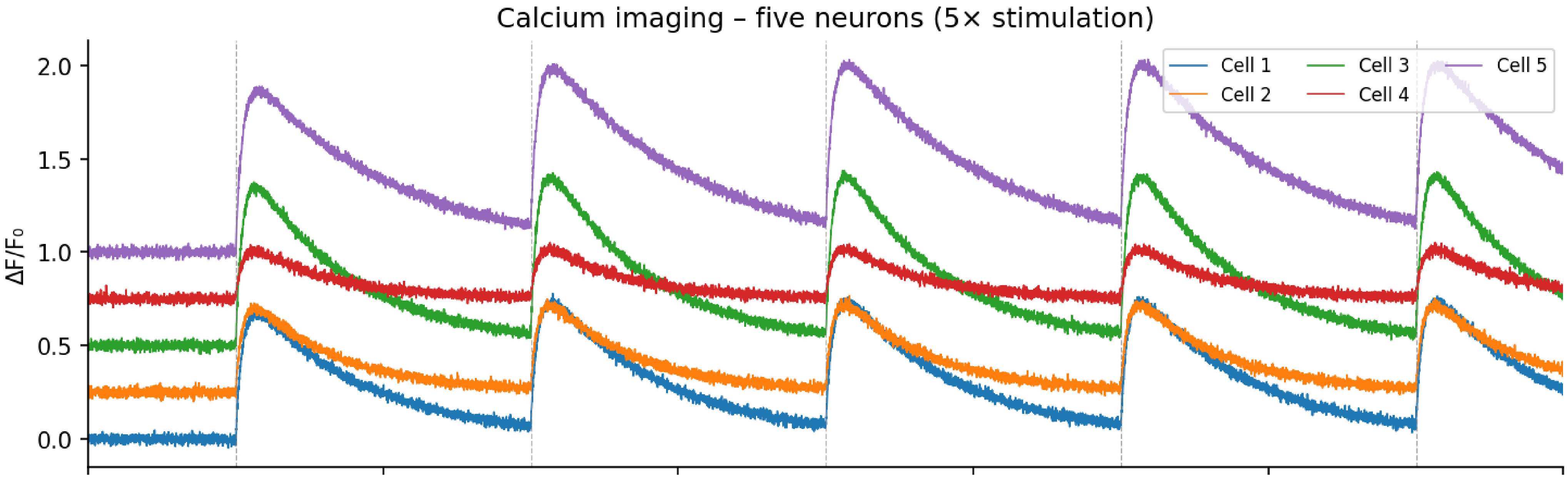

**e** Local field potentials

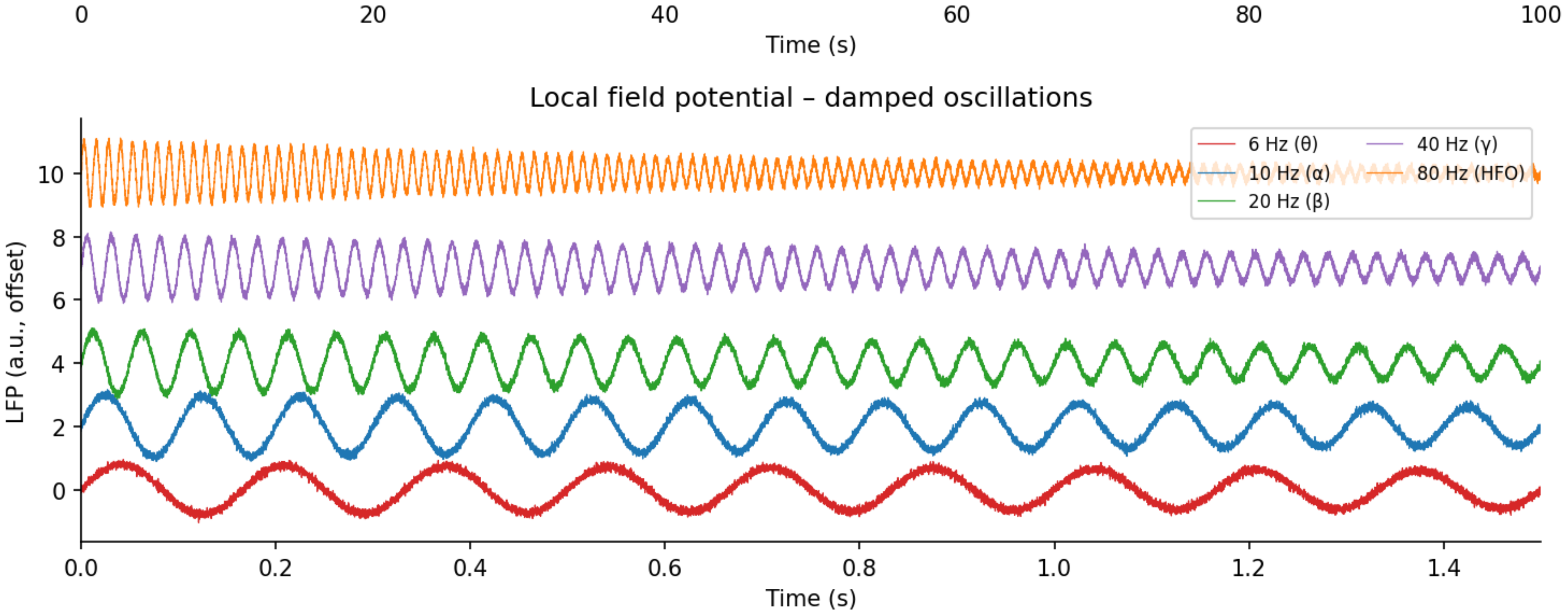



**S1 Fig. Original example figures.** The five synthetic color figures as they were traced with **ddigitize**, LineFormer and WebPlotDigitizer for the tracing comparisons in Figs 4–6, one per page: **(a)** dose-response curves (Eq 9), **(b)** action potentials (Eq 10), **(c)** $Na^+$ currents (Eq 11), **(d)** calcium imaging (Eq 12) and **(e)** local field potentials (Eq 13), with the parameters in S1 Table. Panels b–e are the two panels each of the electrophysiology and time-series figures, cropped and traced separately by all three tools. The images, **ddigitize** sessions and WebPlotDigitizer projects are in the `example_figures` folder of the code repository.
