## Supplementary material for "ddigitize: An Interactive Web-Based Tool for Extracting Data from Scientific Plots": S1 table

**S1 Table. Parameters of the synthetic example figures.** Per-trace parameters of the generating functions of the example figures (Eqs 9–13 in Methods); parameters shared by all traces of a panel are given in the Methods.

| Panel (equation) | Trace | Parameters | Figure |
| --- | --- | --- | --- |
| Dose-response (Eq 9) | Compound A | $EC_{50} = 0.010$ $\mu$M, $n = 1.5$, $E_{\max} = 100\%$ | Fig 4 |
| | Compound B | $EC_{50} = 0.30$ $\mu$M, $n = 1.2$, $E_{\max} = 89\%$ | |
| | Compound C | $EC_{50} = 2.0$ $\mu$M, $n = 2.0$, $E_{\max} = 72\%$ | |
| | Compound D | $EC_{50} = 100$ $\mu$M, $n = 1.3$, $E_{\max} = 94\%$ | |
| Action potentials (Eq 10) | 50, 100, 200, 400 pA | $A_{\mathrm{ahp}} = 5.0$, 7.5, 10.0, 12.5 mV | Fig 5a |
| $Na^+$ currents (Eq 11) | $-60$ mV | $I_{\mathrm{s}} = -3$ pA, $\tau_{\mathrm{act}} = 0.8$ ms, $\tau_{\mathrm{inact}} = 3.0$ ms | Fig 5b |
| | $-40$ mV | $I_{\mathrm{s}} = -12$ pA, $\tau_{\mathrm{act}} = 0.7$ ms, $\tau_{\mathrm{inact}} = 4.5$ ms | |
| | $-20$ mV | $I_{\mathrm{s}} = -32$ pA, $\tau_{\mathrm{act}} = 0.6$ ms, $\tau_{\mathrm{inact}} = 7.0$ ms | |
| | 0 mV | $I_{\mathrm{s}} = -175$ pA, $\tau_{\mathrm{act}} = 0.5$ ms, $\tau_{\mathrm{inact}} = 13.0$ ms | |
| | 20 mV | $I_{\mathrm{s}} = -340$ pA, $\tau_{\mathrm{act}} = 0.5$ ms, $\tau_{\mathrm{inact}} = 22.0$ ms | |
| Calcium imaging (Eq 12) | Cell 1 | $b = 0.00$, $A = 0.85$, $\tau_{\mathrm{decay}} = 8.0$ s | Fig 6a |
| | Cell 2 | $b = 0.25$, $A = 0.60$, $\tau_{\mathrm{decay}} = 6.0$ s | |
| | Cell 3 | $b = 0.50$, $A = 1.10$, $\tau_{\mathrm{decay}} = 7.0$ s | |
| | Cell 4 | $b = 0.75$, $A = 0.35$, $\tau_{\mathrm{decay}} = 5.5$ s | |
| | Cell 5 | $b = 1.00$, $A = 1.05$, $\tau_{\mathrm{decay}} = 10.0$ s | |
| Local field potentials (Eq 13) | 6 Hz ($\theta$) | $f = 6$ Hz, $\tau = 5.0$ s, $A = 0.8$, $c = 0$ | Fig 6b |
| | 10 Hz ($\alpha$) | $f = 10$ Hz, $\tau = 3.0$ s, $A = 1.0$, $c = 2$ | |
| | 20 Hz ($\beta$) | $f = 20$ Hz, $\tau = 2.0$ s, $A = 1.0$, $c = 4$ | |
| | 40 Hz ($\gamma$) | $f = 40$ Hz, $\tau = 1.5$ s, $A = 1.0$, $c = 7$ | |
| | 80 Hz (HFO) | $f = 80$ Hz, $\tau = 0.8$ s, $A = 1.0$, $c = 10$ | |
