## Supplementary material for "ddigitize: An Interactive Web-Based Tool for Extracting Data from Scientific Plots": s2 fig

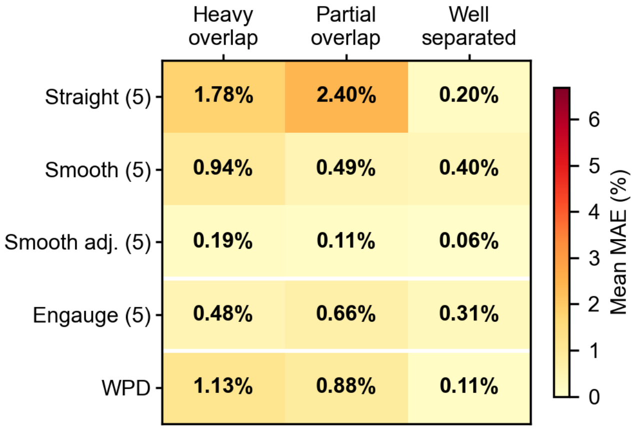


**S2 Fig. Mean MAE on the 12-curve benchmark figures.** As Fig 9, for the 12-curve figures of the three curve families (BW solid style), traced with five points per curve. Each cell shows the mean absolute error (percentage of y-range) for one tool (rows) and overlap condition (columns), averaged over the 12 curves; every tool traced all 12 curves in each figure. The color scale is the same as in Fig 9.
