## Supplementary material for "ddigitize: An Interactive Web-Based Tool for Extracting Data from Scientific Plots": s2 file

### Sigmoid: well separated

#### 1 curve

**Original (color) — no tracing**

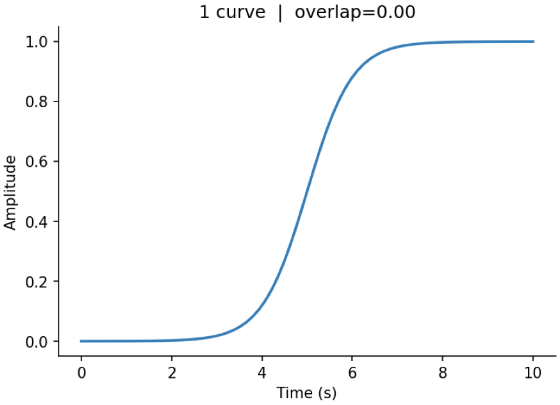


**Original (color) — tracing black**

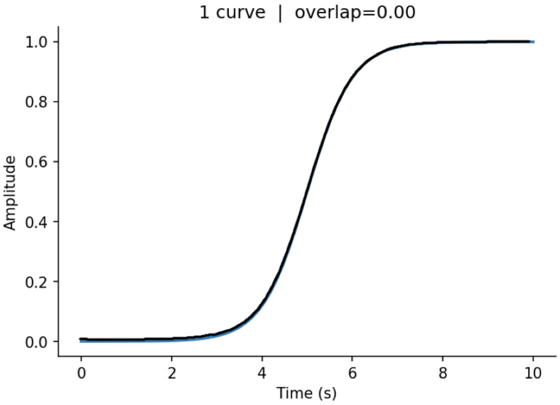


**Original (BW dashed) — tracing color**

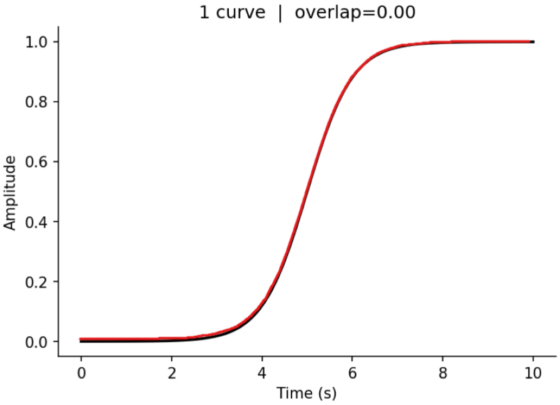


**Original (BW solid) — tracing color**

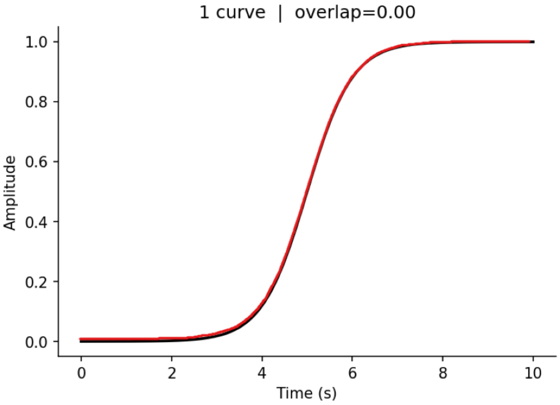


#### 2 curves

**Original (color) — no tracing**

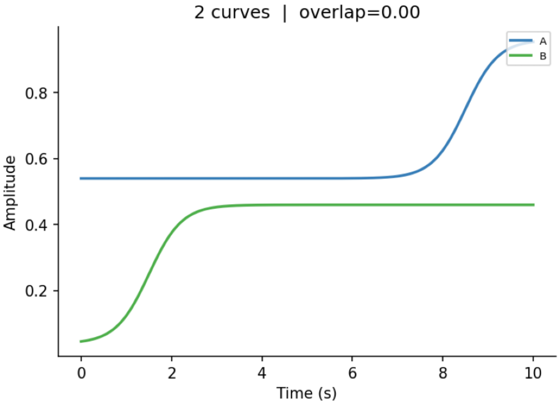


**Original (color) — tracing black**

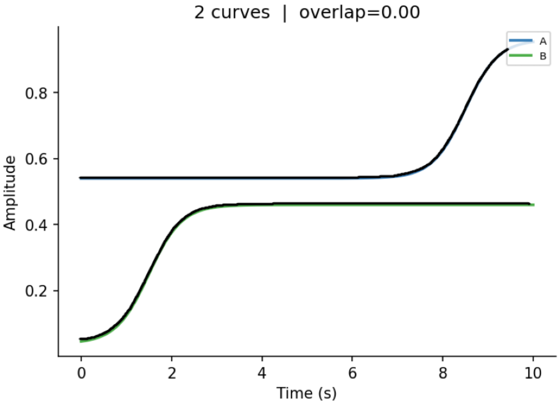


**Original (BW dashed) — tracing color**

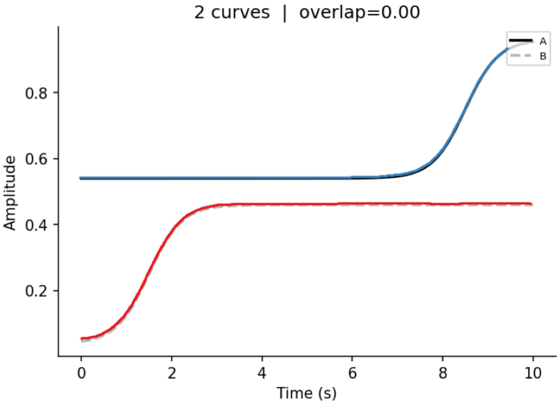


**Original (BW solid) — tracing color**

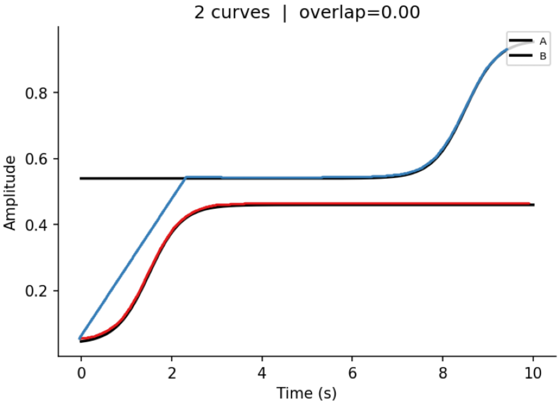

### Sigmoid: well separated

#### 4 curves

**Original (color) — no tracing**

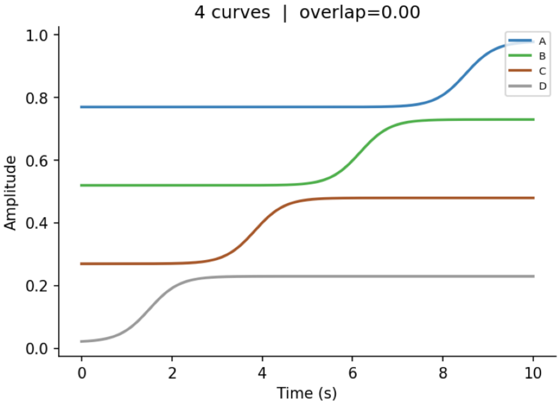


**Original (color) — tracing black**

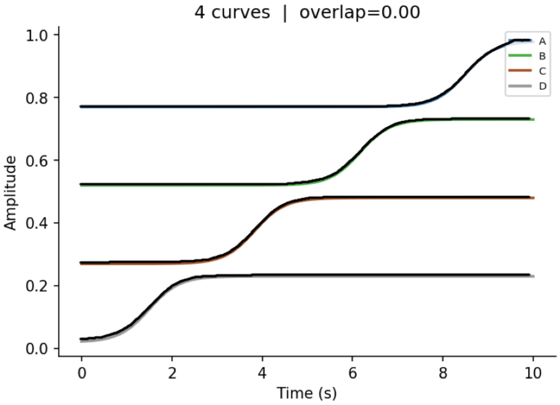


**Original (BW dashed) — tracing color**

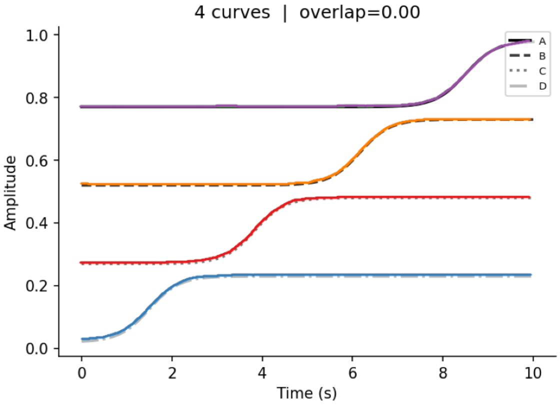


**Original (BW solid) — tracing color**

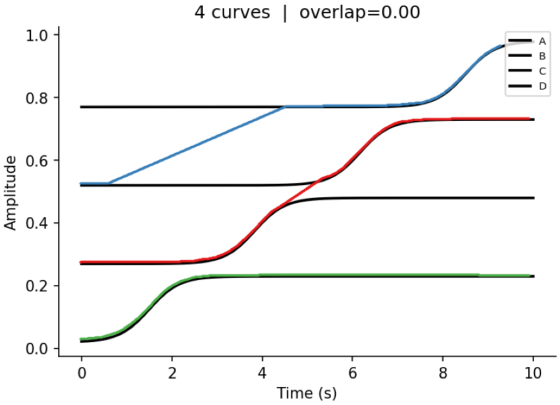


#### 8 curves

**Original (color) — no tracing**

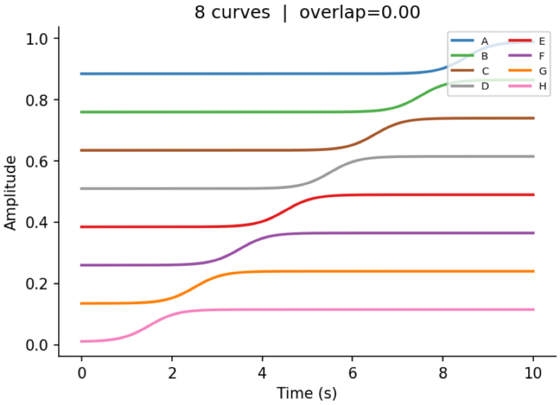


**Original (color) — tracing black**

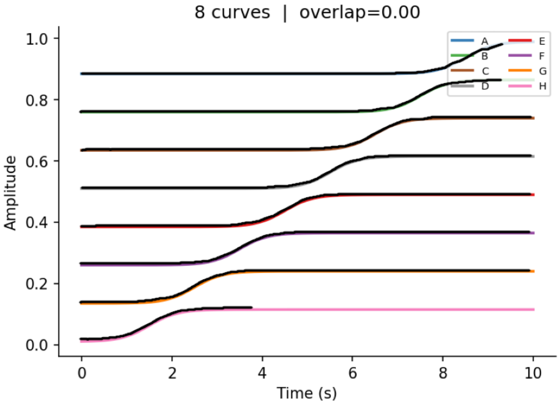


**Original (BW dashed) — tracing color**

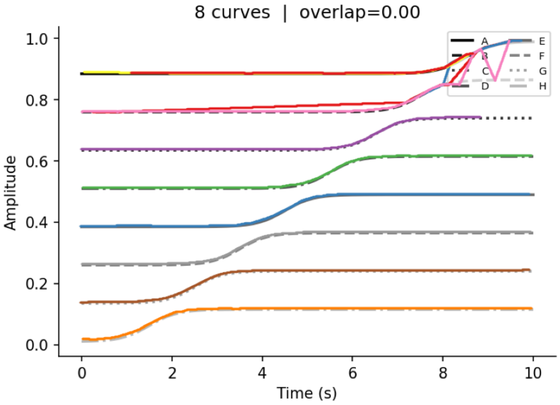


**Original (BW solid) — tracing color**

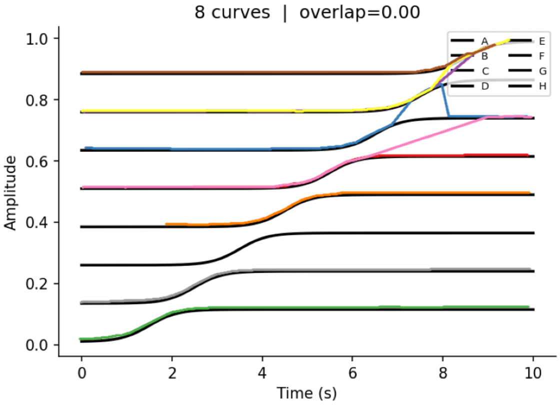

### Sigmoid: well separated

#### 12 curves

**Original (color) — no tracing**

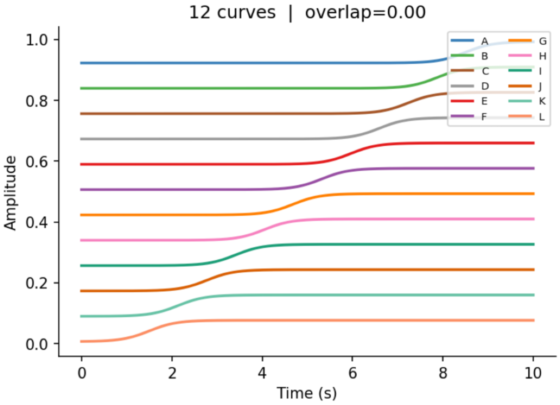


**Original (color) — tracing black**

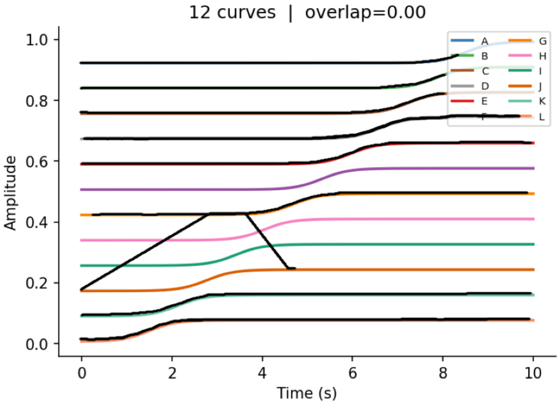


**Original (BW dashed) — tracing color**

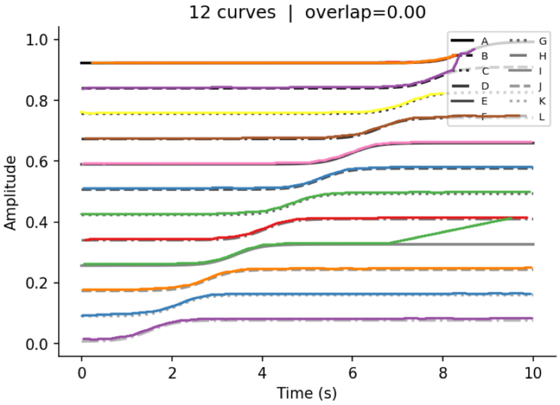


**Original (BW solid) — tracing color**

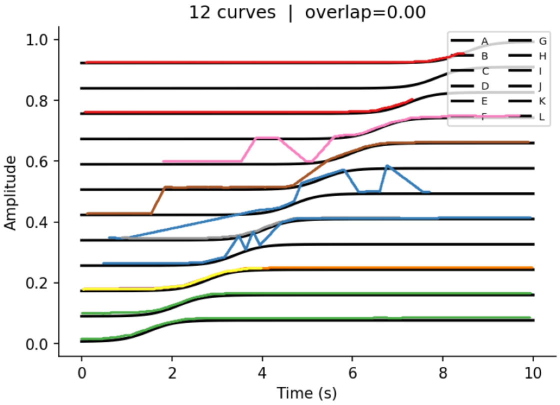


#### 1 curve<br>Alpha: partial overlap

**Original (color) — no tracing**

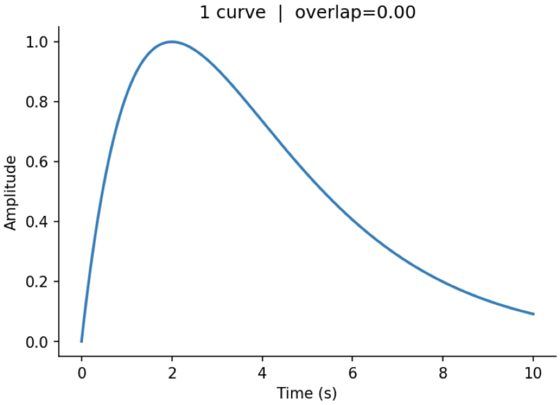


**Original (color) — tracing black**

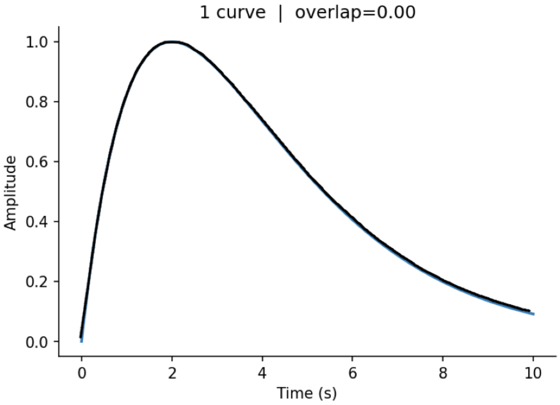


**Original (BW dashed) — tracing color**

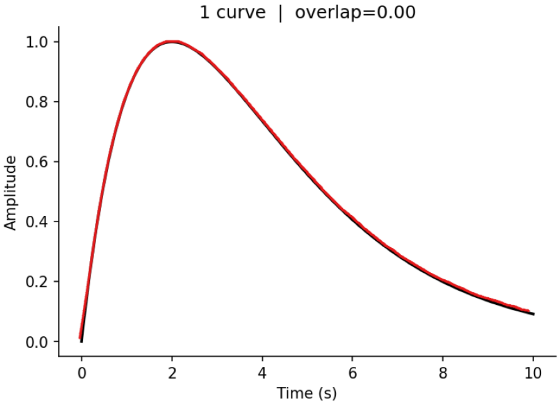


**Original (BW solid) — tracing color**

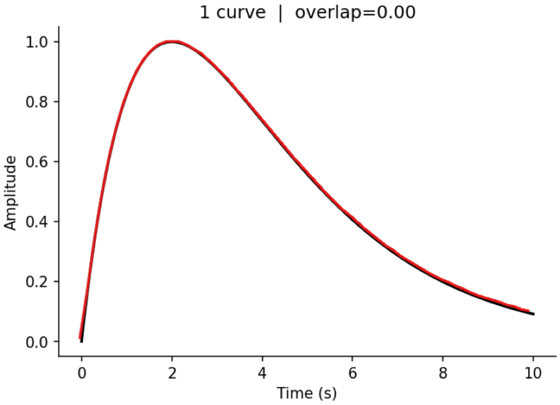

### Alpha: partial overlap

#### 2 curves

**Original (color) — no tracing**

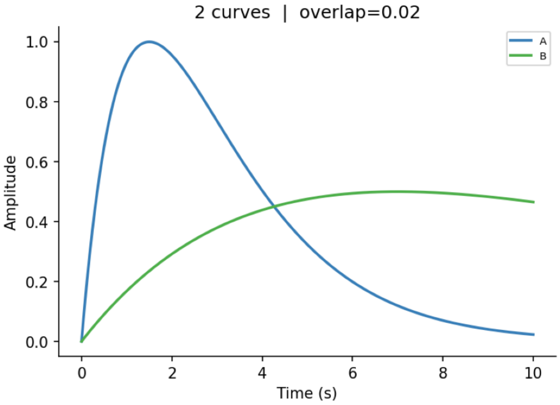


**Original (color) — tracing black**

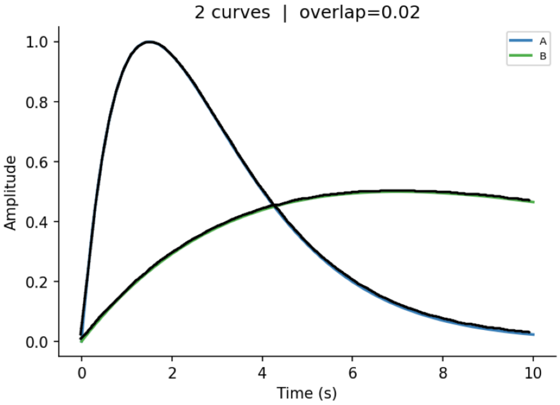


**Original (BW dashed) — tracing color**

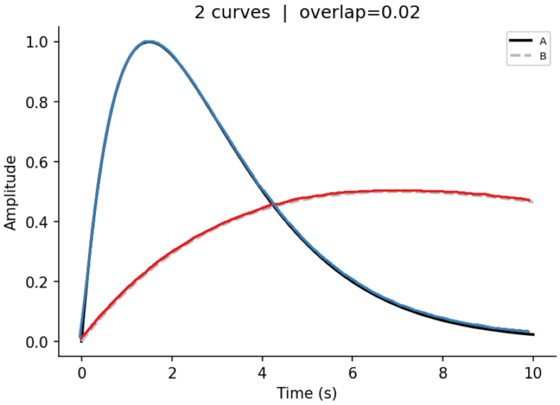


**Original (BW solid) — tracing color**

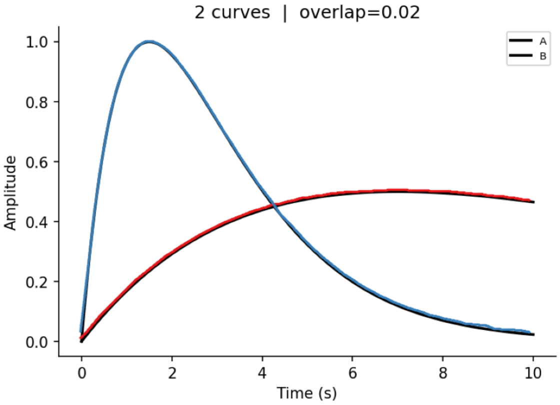


#### 4 curves

**Original (color) — no tracing**

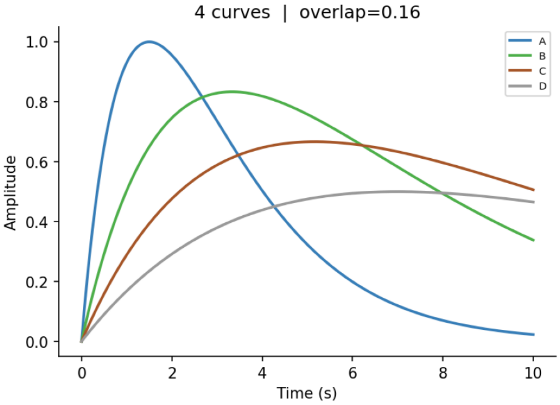


**Original (color) — tracing black**

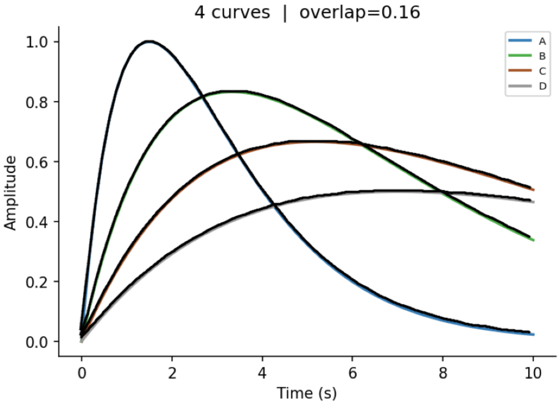


**Original (BW dashed) — tracing color**

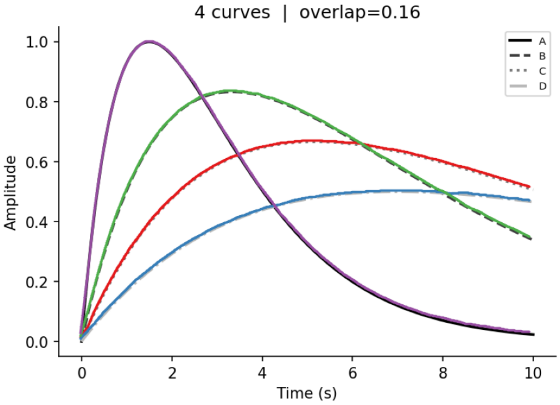


**Original (BW solid) — tracing color**

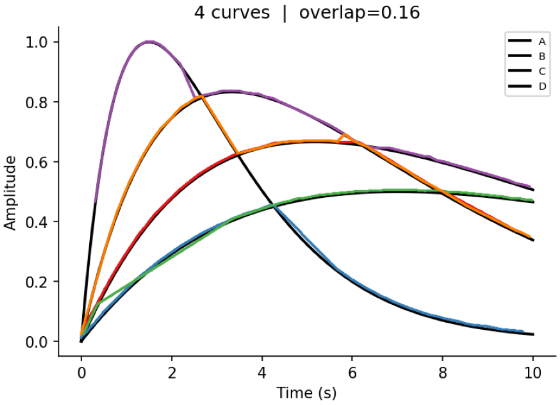

### Alpha: partial overlap

#### 8 curves

**Original (color) — no tracing**

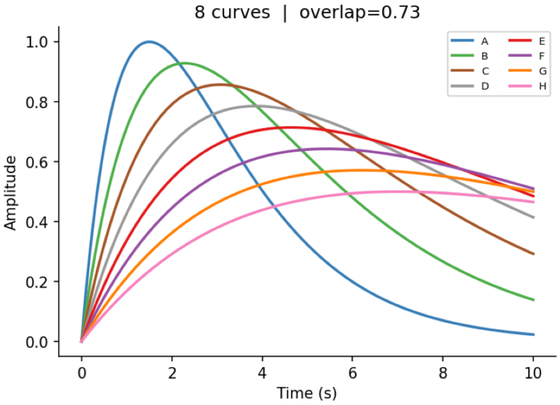


**Original (color) — tracing black**

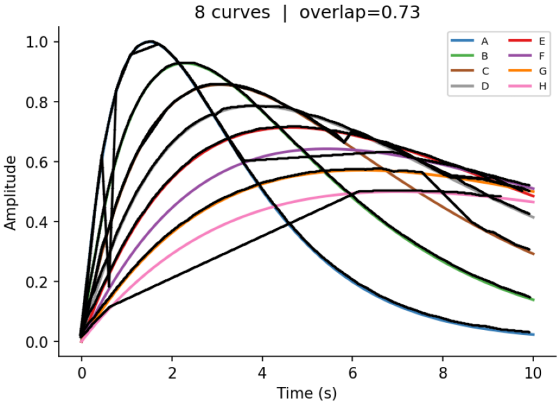


**Original (BW dashed) — tracing color**

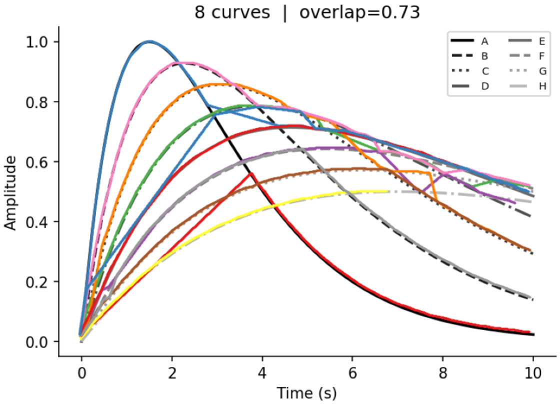


**Original (BW solid) — tracing color**

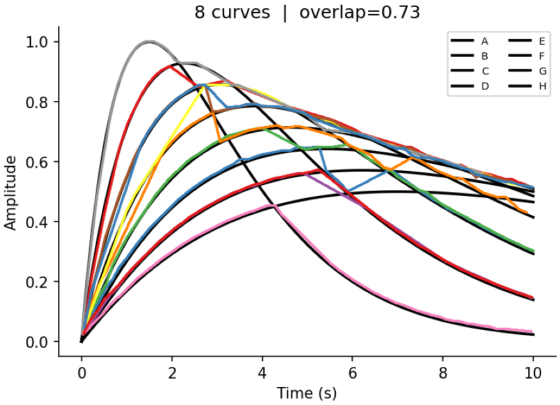


#### 12 curves

**Original (color) — no tracing**

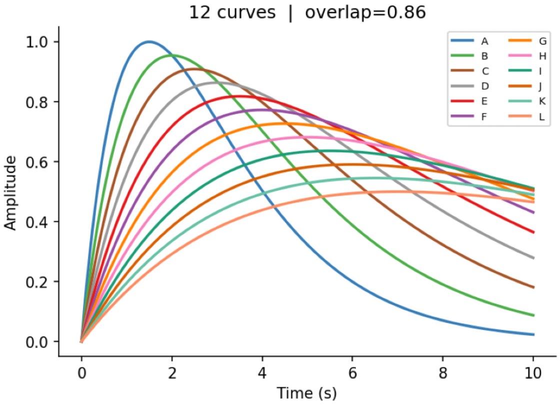


**Original (color) — tracing black**

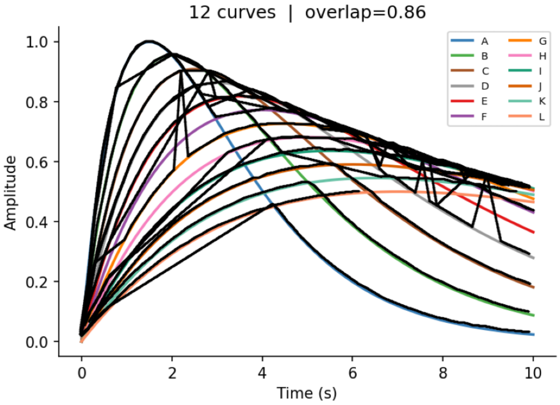


**Original (BW dashed) — tracing color**

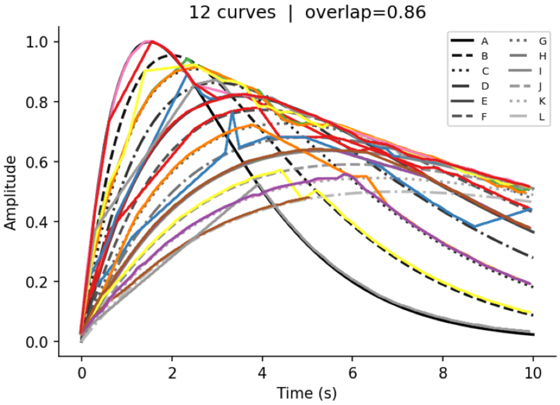


**Original (BW solid) — tracing color**

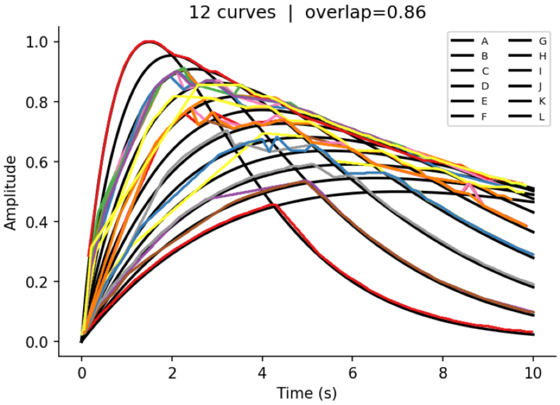

### Exp decay: heavy overlap

#### 1 curve

**Original (color) — no tracing**

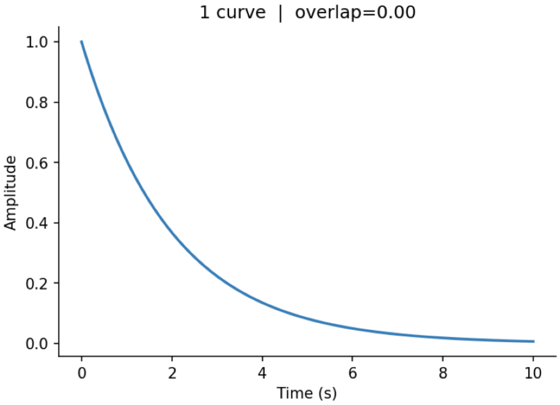


**Original (color) — tracing black**

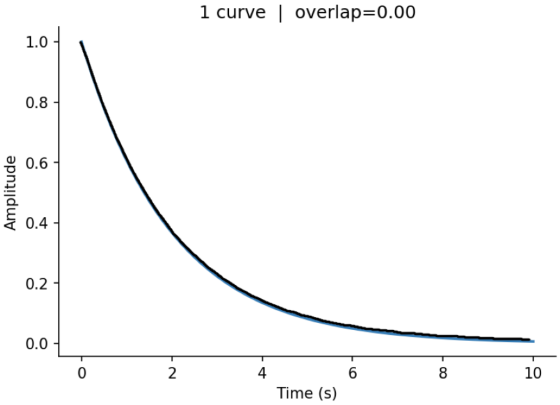


**Original (BW dashed) — tracing color**

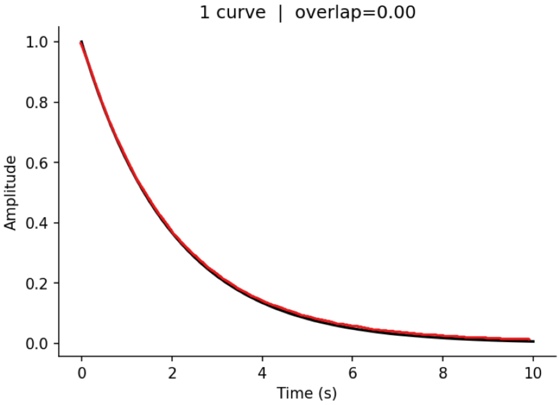


**Original (BW solid) — tracing color**

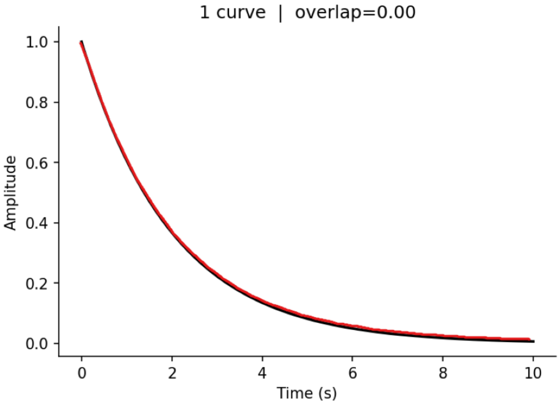


#### 2 curves

**Original (color) — no tracing**

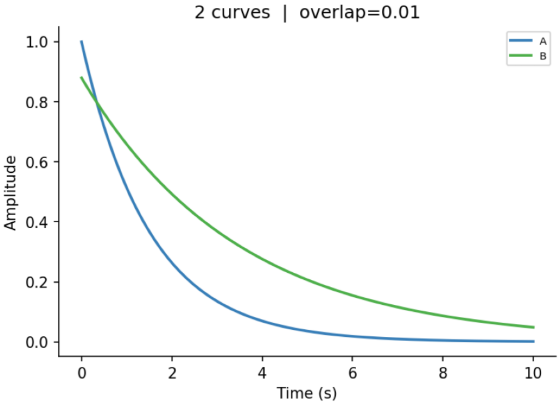


**Original (color) — tracing black**

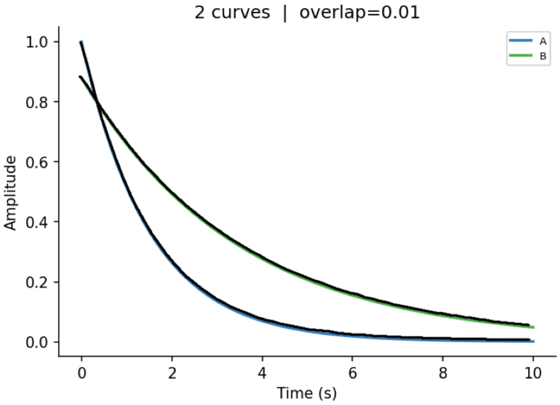


**Original (BW dashed) — tracing color**

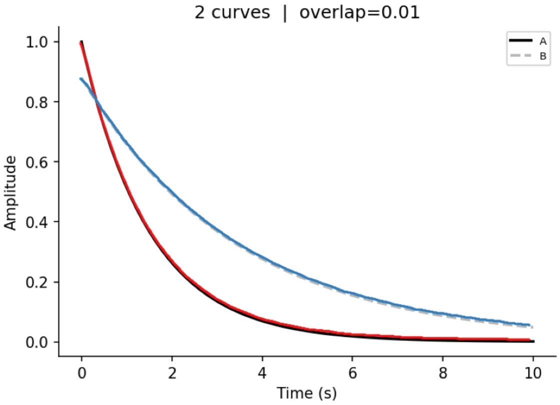


**Original (BW solid) — tracing color**

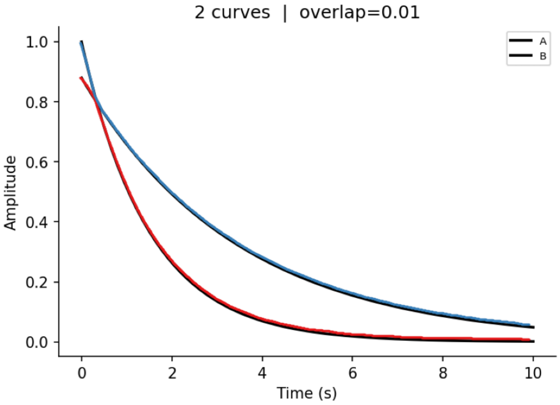

### Exp decay: heavy overlap

#### 4 curves

**Original (color) — no tracing**

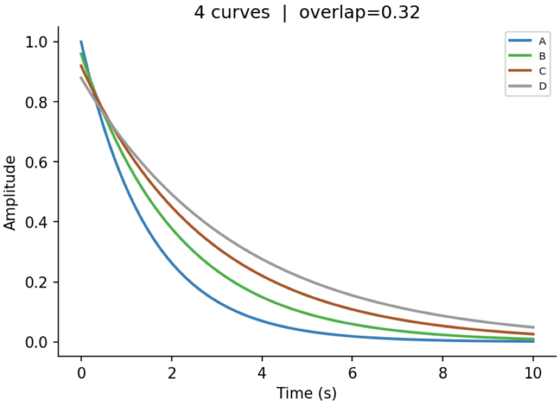


**Original (color) — tracing black**

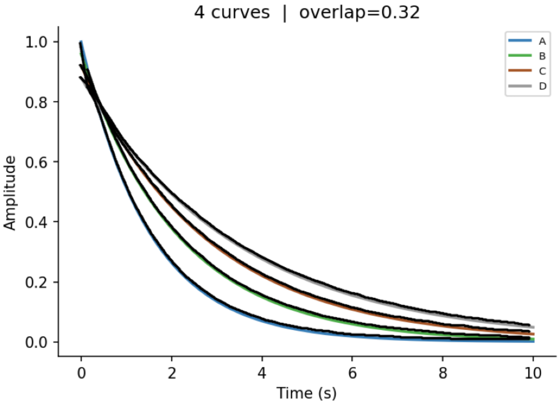


**Original (BW dashed) — tracing color**

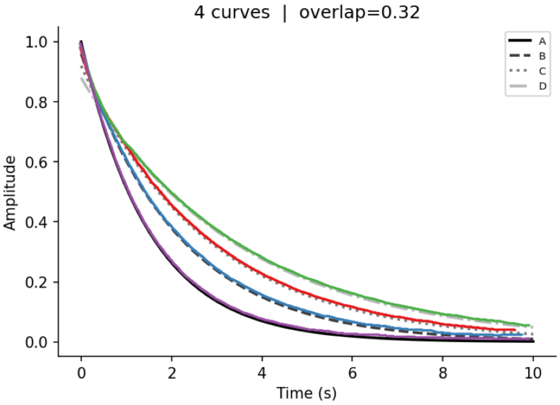


**Original (BW solid) — tracing color**

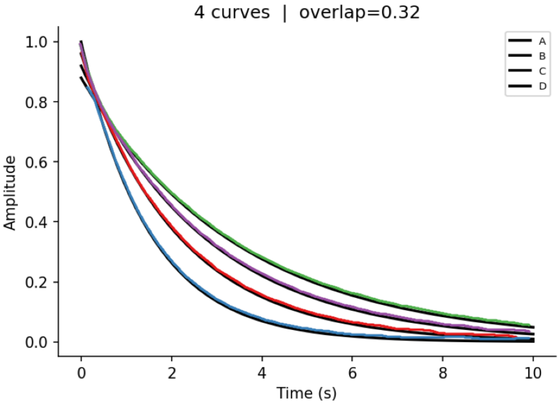


#### 8 curves

**Original (color) — no tracing**

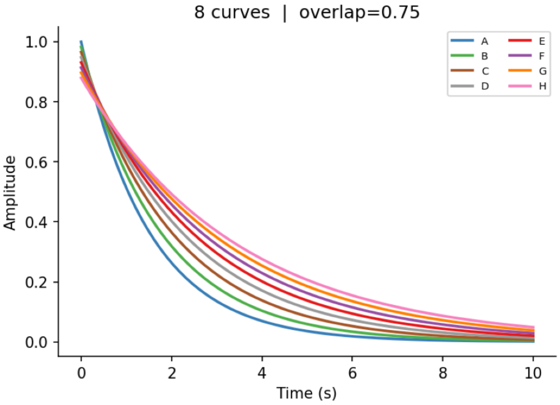


**Original (color) — tracing black**

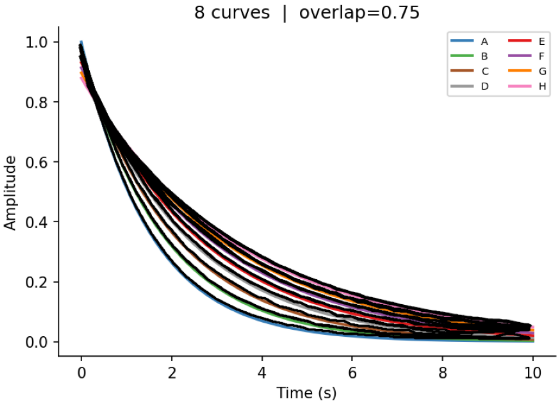


**Original (BW dashed) — tracing color**

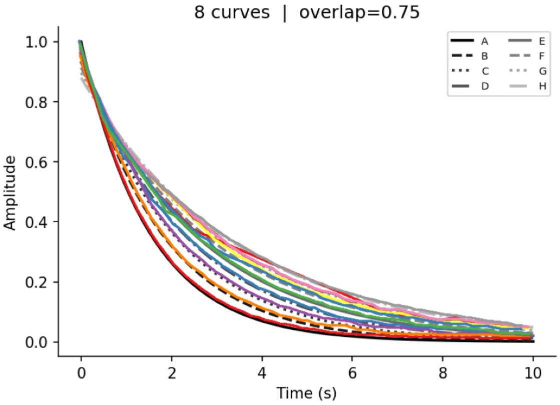


**Original (BW solid) — tracing color**

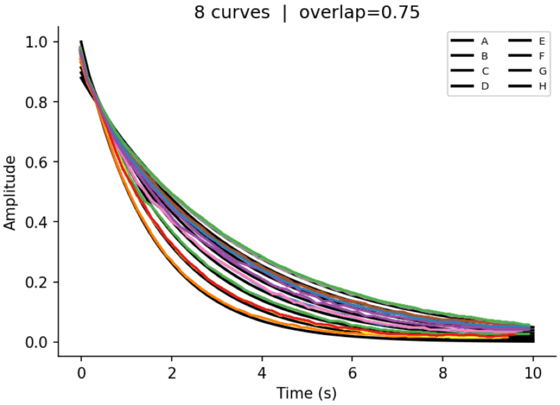

### Exp decay: heavy overlap

#### 12 curves

**Original (color) — no tracing**

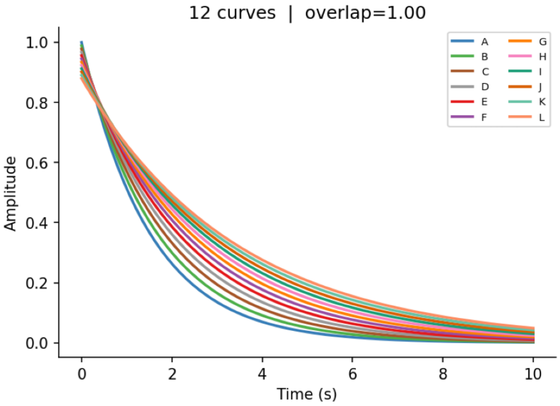


**Original (color) — tracing black**

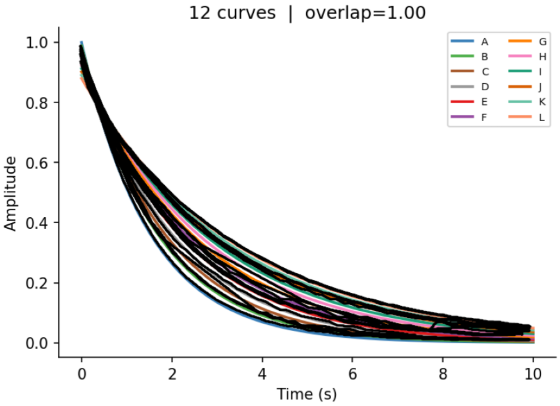


**Original (BW dashed) — tracing color**

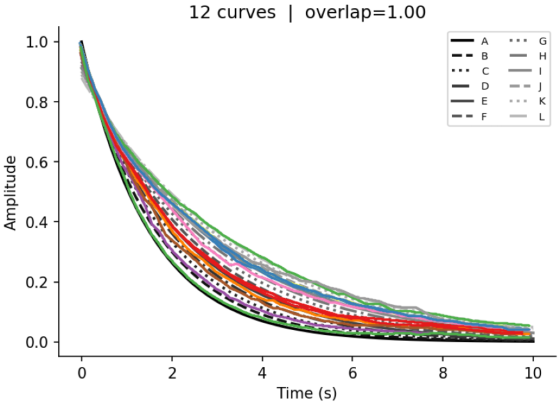


**Original (BW solid) — tracing color**

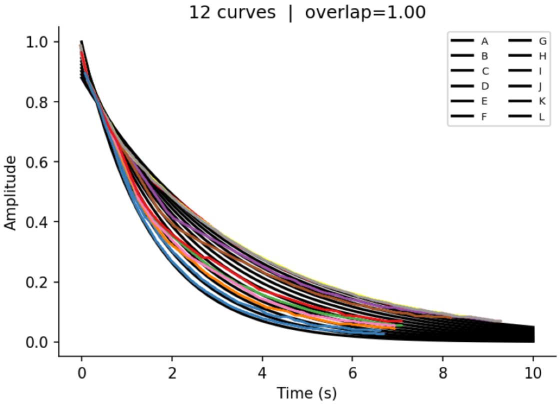
